# UV fluorescence: an overlooked component of caterpillar anti-predator defence?

**DOI:** 10.64898/2026.12.11.773212

**Authors:** Rhoslyn Howroyd, Jamie C. Weir, Matthew B. V. Bell

## Abstract

Although visual signals shape predator-prey interactions, those outside the human-visible spectrum remain poorly understood. Ultraviolet (UV) fluorescence is a prominent example of a widespread visual phenomenon among animals the function of which is unclear. Here, we combine a systematic survey of Lepidopteran larvae with a field experiment to test whether UV fluorescence influences predation in artificial caterpillar-like prey items. We detected UV fluorescent markings in 49 of 102 surveyed caterpillar species, revealing that this trait is substantially more widespread than previously documented. Fluorescence showed no association with five major anti-predator traits—aposematism, crypsis, eyespots, hairs, and spines—but was strongly phylogenetically conserved. In our field experiments on caterpillar model prey, both solid (0.19) and striped (0.24) UV fluorescent patterns reduced attack probability by wild birds compared with non-fluorescent controls (0.52). These findings demonstrate that UV fluorescence can alter predator behaviour, with the potential to function as an anti-predator signal in caterpillars. The absence of associations with conventional defensive traits suggests that UV fluorescence may represent a distinct, overlooked component of caterpillar defence. More generally, our results highlight how signals outside the human-visible spectrum can shape ecological interactions and underscore the importance of studying visual signals from the receiver’s perspective.

## Background

Anti-predator signalling traits convey information from a sender (the prey) to a receiver (the predator), altering the behaviour of the prospective predator so as to increase the probability of prey survival (Stevens, 2007). Within the context of the visual sensory system, examples of such signals include crypsis, aposematism, and deimatic (‘startle’) colour patterns. In many cases, these mechanisms can operate in conjunction, when viewed under different conditions or by different predators. For example, many nudibranch species appear cryptic when observed at a distance, but toxic species have conspicuous aposematic markings when viewed at close range (van den Berg, Endler and Cheney, 2023). The suite of mechanisms employed by a species can vary over its lifetime, as its behaviour and ecological circumstances change—in the Spicebush Swallowtail *Papilio troilus*, first instar larvae mimic bird guano while later instars develop eyespots that are said to resemble snakes and form part of a deimatic defensive display (Hall and Butler, 2015; Postema, 2022). Unsurprisingly, the vast majority of well-documented visual anti-predator signals occur within the human-visible spectrum (∼400-700nm) (Ramamurthy and Lakshminarayanan, 2014). However, many animals have visual abilities lying outside this range (Cronin and Bok, 2016; Penteriani and Delgado, 2017) such that colour patterns and markings occurring in other parts of the spectrum are also important for intra- and inter-specific interactions.

Ultraviolet (UV) fluorescent markings—perhaps most familiar to a general audience as the bright emission observed in scorpions under UV light—have been documented across an increasingly diverse range of taxa, including mammals (Kohler *et al*., 2019; Travouillon *et al*., 2023), fish (Sparks *et al*., 2014), and birds (Arnold, Owens and Marshall, 2002). UV fluorescence occurs when short wavelength (UV) light is absorbed by a chemical fluorophore and emitted at a lower wavelength (i.e., human-visible light) (Marshall and Johnsen, 2017) (Figure 1). UV markings vary in function—for example, in wild-type budgerigars, fluorescence is an important signal for sexual selection, with both males and females showing preference for individuals with fluorescing plumage (Arnold, Owens and Marshall, 2002). In most cases, however, any ecological function of UV fluorescence remains unknown.

**Figure 1.**
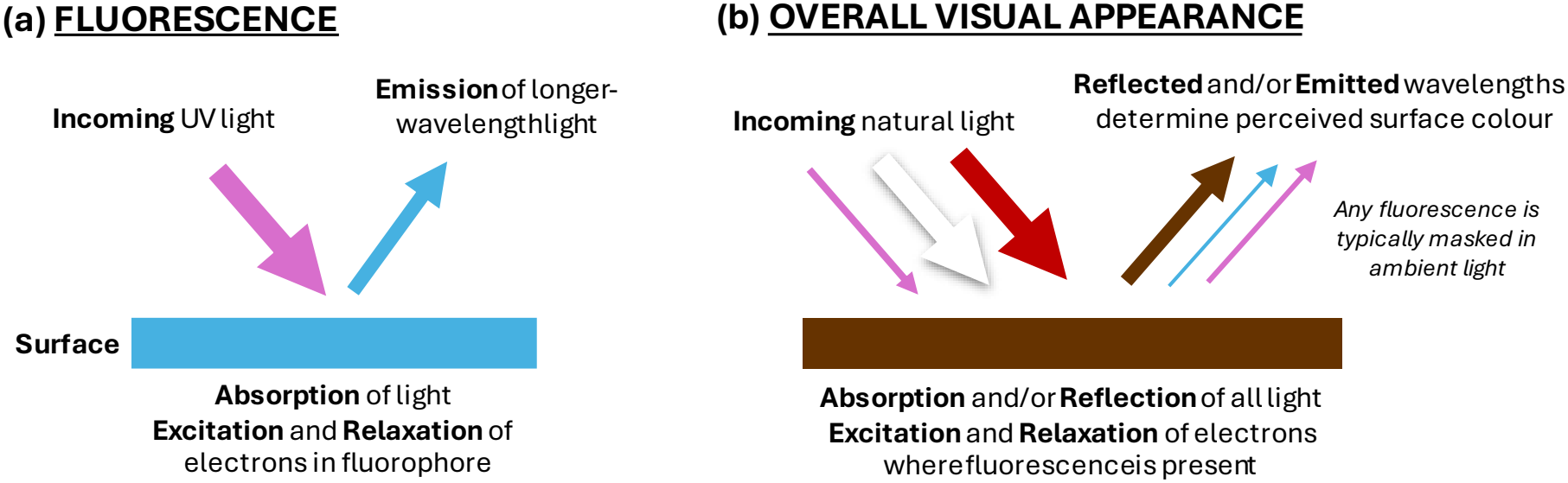
The mechanics of UV fluorescence and the factors underlying surface colour perception. (a) Fluorescence occurs when incoming UV light excites electrons in a molecular fluorophore. Electrons lose energy as heat while in the induced excited, higher-energy state. When the electrons fall back to their ground state (‘relaxation’), they emit light at a longer wavelength due to the loss of energy (following from the Planck-Einstein relation, 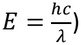. Consequently, less energy is always emitted than absorbed in UV fluorescence. (b) Natural ambient light is typically composed of substantial quantities of visible (white) and infrared light, with small quantities of UV. The particular wavelengths of light absorbed and/or reflected by a surface—mediated through the perceptual apparatus of an observing organism—determine how its colour is perceived. In natural light, UV fluorescence will typically be drowned out by illumination in other parts of the spectrum. For UV fluorescence to be ecologically significant it needs to occur: under generally low ambient light levels (e.g. at night); in such a way that it contrasts with the surrounding environment; or, in a region of the spectrum to which the observing organism is particularly sensitive.

Caterpillars are widespread and ecologically significant insects, exerting top-down pressure within food-webs as abundant herbivores, as well providing an abundant food source for species at higher trophic levels, such as insectivorous birds. As the life history stage of butterflies and moths focused primarily on growth and energy accumulation, caterpillars possess a range of anti-predator defensive mechanisms, including camouflage, damaging or threatening morphological structures (e.g., hairs and spines), and warning colours that advertise the presence of noxious chemical defences. Evidence of UV fluorescent markings in caterpillars is scarce, with only a few anecdotal examples recorded in the literature (Moskowitz, 2017; Sourakov, 2017; Henwood, Sterling and Lewington, 2020; Czarnecki, Manderino and Parry, 2022) (Figure 2a). A range of different patterns have been observed, including horizontal stripes down the body as in *Danaus plexippus* (Sourakov, 2017), solid UV coverage such as in *Calliteara pudibunda* (Henwood, Sterling and Lewington, 2020), and discrete, non-repeating patches of UV, such as in *Asbolis capucinus*—which potentially contribute to a “false-head” decoy signal (Sourakov, 2017). As yet, there has been no systematic exploration of the taxonomic scope and function of UV fluorescent markings within the Lepidoptera.

**Figure 2.**
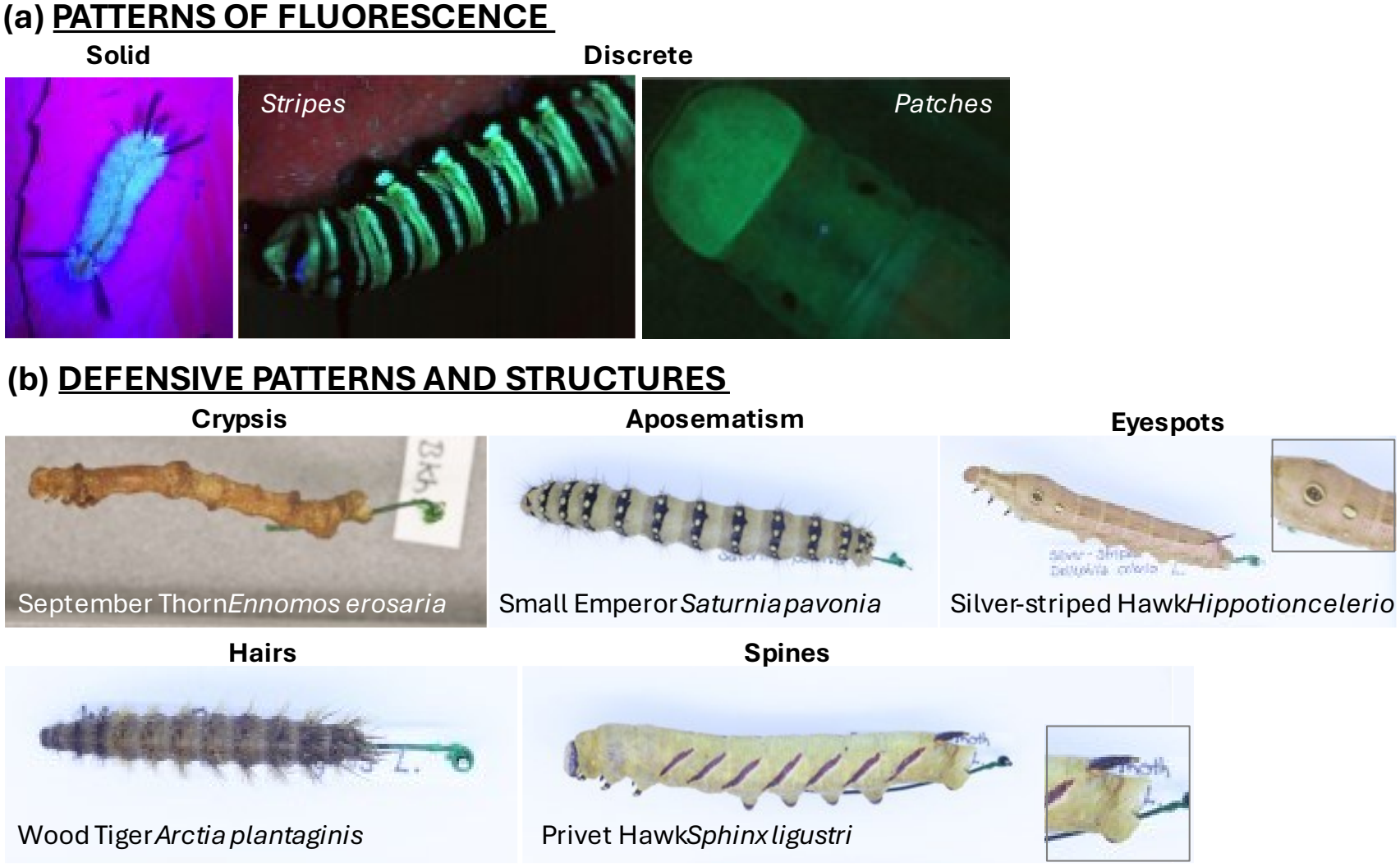
Patterns of fluorescence and major defensive morphological traits in caterpillars. (a) Documented fluorescent patterns can include solid, all-over coverage (Pale Tussock *Calliteara pudibunda*) or discrete markings, occurring as regular stripes (Monarch butterfly *Danaus plexippus*) along the body (Monk Skipper *Absolis capucinus*) or patches. (b) Defensive colour patterns and structures employed in our comparative analyses were crypsis, aposematism, eyespots, hairs, and spines. Photos reproduced from (Moskowitz, 2017) and (Sourakov, 2017).

Lepidopteran caterpillars offer a highly tractable system in which to investigate the general role of UV fluorescent markings in inter-specific interactions. By matching background levels of UV fluorescence and/or reflectance, these patterns could enhance visual camouflage for observer (predator) species with sensitivity to the relevant regions of the spectrum (Figure 3). Equally, by contrasting with the surrounding environment, fluorescent patterns could establish or embellish aposematic patterns. Specifically, UV fluorescence could achieve effective aposematism via two mechanisms: (1) **enhancing contrast in UV <u>reflectance</u>** relative to either (a) the background environment or (b) adjacent pattern elements on the body, by differentially absorbing UV wavelength light (Hausmann *et al*., 2003); and/or (2) **directly signalling via <u>conspicuous fluorescence</u>**, particularly at night or under low light conditions when UV fluorescence is brightest (Marshall and Johnsen, 2017; Leavell *et al*., 2018).

**Figure 3.**
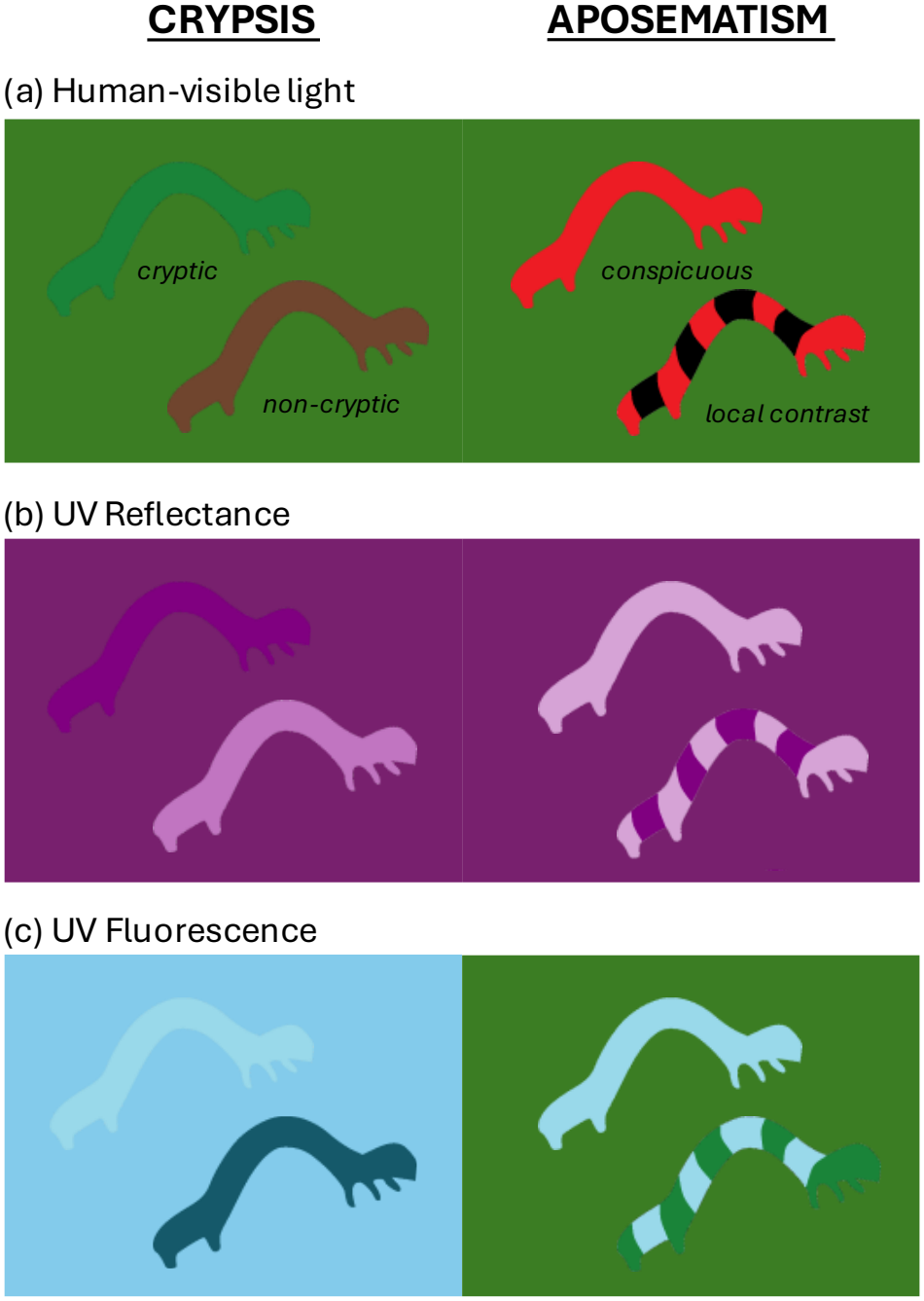
How UV fluorescence could contribute to signalling crypsis and aposematism. In simple terms, crypsis is achieved by matching the surrounding environment, as perceived by the observing organism. This operates across all axes of visual information relevant to the observer, including, for example, UV reflectance or ambient levels of UV fluorescence, if this exists. Aposematism operates by making an organism deliberately conspicuous to advertise the presence of other defensive attributes. This is achieved by contrast with the background environment and/or local patches or patterns of high contrast markings on the individual’s body. Aposematic markings can be achieved in the (a) human-visible portion of the spectrum, or in (b) different patterns of UV reflectance, or in (c) perceptible UV fluorescence against the background environment. It is noteworthy that because UV fluorescence operates by absorbing UV light and remitting it at a longer wavelength, an observing organism sensitive only to UV reflectance can still perceive a fluorescent organism as visually distinct, because it is differentially absorbing and/or reflecting UV relative to the environment.

Although we have little idea how widespread UV fluorescent markings are in Lepidopteran larvae, they clearly have the potential to perform important signalling functions for species with appropriate spectral sensitivity (e.g., birds). Here, we systematically survey the final instar caterpillars of over 100 macrolepidopteran species, using preserved museum specimens, to test for the presence of UV fluorescent markings. Traits such as aposematism often co-occur with other structural body defences, such as spikes and spines (Speed and Ruxton, 2005; McLellan, Cuthill and Montgomery, 2023). To shed light on the function of UV fluorescent patterns in caterpillars, we employed phylogenetic comparative models to test whether fluorescence is associated with other human-visible markings (crypsis and aposematism) and structural defences (eyespots, hairs, spines). We also quantify the extent to which UV fluorescence is phylogenetically conserved across our suite of Lepidopteran taxa. In addition, to test the potential impacts of UV fluorescent patterns on predation risk, we carried out a field experiment using artificial caterpillar-like prey targets exposed to wild bird populations. We show that UV fluorescence is surprisingly widespread in caterpillars and that it can alter predator behaviour, revealing an overlooked dimension of anti-predator signalling.

## Methods

### Surveying caterpillars for fluorescence and other defensive traits

To determine the prevalence of UV fluorescent patterns, we surveyed the dried (‘blown’) final instar caterpillar species of 102 Lepidopteran species held in the collections of the National Museums of Scotland (National Museums Collection Centre, Granton, Edinburgh). For an account of this preservation method, see Scudder, 1874; Hammond, 1960. Assaying museum specimens for fluorescence (Hausmann *et al*., 2003; Travouillon *et al*., 2023) allowed us to examine a taxonomically diverse range of Lepidoptera, without the limitations imposed by the seasonal availability of caterpillars in the field or variation in their geographical distribution. Specimens were photographed under visible light and UV light (Veetop UV torch, 100LED 18W 395nm) using the NMCC photography equipment and light box. Photographs were taken on a 1/13 shutter speed and ISO 200, increasing shutter speed to reduce light exposure as required on a per photo basis. For each species examined, we noted evidence of UV markings and recorded the presence of other anti-predator defensive traits (Table S1) based on inspection of the specimens and relevant literature (Henwood, Sterling and Lewington, 2020): cryptic colouration, aposematic colouration, eyespot patterns, hairs, and spines (Figure 2b). We combined our observational data on the presence of UV fluorescence with pre-existing opportunistic records in other caterpillar species (*n* = 18 spp.) (Moskowitz, 2017; Sourakov, 2017; Henwood, Sterling and Lewington, 2020; Czarnecki, Manderino and Parry, 2022).

### Testing the association of fluorescence with other defensive traits

To test whether UV fluorescence in caterpillars is systematically associated with other defensive, anti-predator traits, we employed a phylogenetic comparative approach using the package ‘ape’ (Paradis and Schliep, 2019) in *R* v.4.6.1 (R Core Team, 2024). To control for relatedness, we constructed an ultrametric phylogenetic tree of our study species (*n* = 120 spp.) based on the most recent taxonomic classifications, using the ‘taxize’ package (Chamberlain and Szöcs, 2013). We ran individual phylogenetic generalised linear mixed effect models (with a binomial error distribution) to test whether the presence/absence of UV fluorescence was associated with the presence/absence of each of five key anti-predator traits: aposematic colouration, crypsis, eyespots, hairs, and spines.

### Testing the impact of fluorescent markings on attack rate by wild birds

To test for any potential anti-predator function of UV fluorescent markings, we used plasticine caterpillar models with different colour patterns exposed to predation by wild birds (Howe, Lövei and Nachman, 2009; Czarnecki, Manderino and Parry, 2022) (Figure 4). We created model ‘caterpillars’ using 6.6g of plasticine (Chromacolour Newplast, ‘ginger’ colour) rolled into a 7cm long cylinder, which was arched in the middle to mimic the body form of a geometrid ‘looper’ type caterpillar. We developed artificial UV fluorescent colour patterns by applying UV fluorescent acrylic paint (GlowTec Starglow Thin Clear UV Green, fluorescing at 365nm) to the models. Models were assigned to one of three treatment groups:

**Figure 4.**
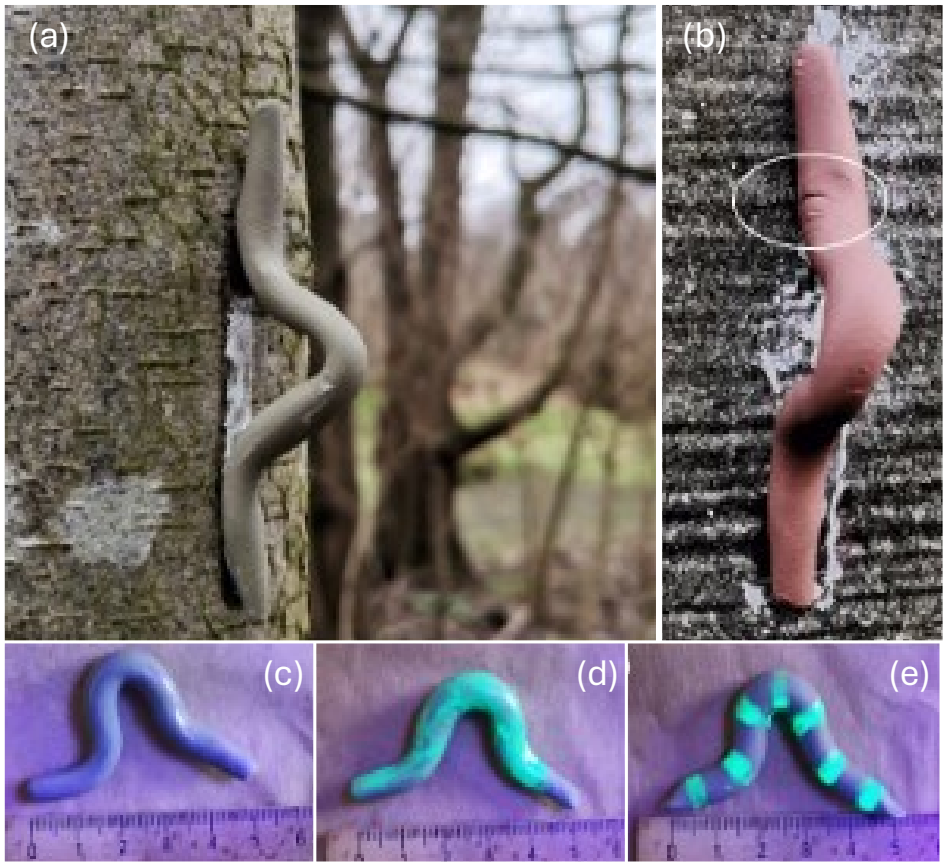
Plasticine caterpillar-like prey items exposed to predation by wild birds, and UV fluorescent colour pattern treatment groups. (a) Models were placed attached to trees in the Bawsinch Nature Reserve (Edinburgh, United Kingdom) and exposed to bird predation. (b) Models were inspected 26 hrs after placement to record attack rates, evidenced by peck marks (highlighted in white circle). The three plasticine model treatment groups were (c) non-UV fluorescent negative control, (d) solid UV fluorescent colouration, and (e) striped UV fluorescent pattern. Models (c-e) shown under 395nm illumination.

#### Solid UV

Based on the caterpillar of the Pale Tussock moth (*Calliteara pudibunda*), we painted the whole model in a solid layer of fluorescent paint.

#### Striped UV

Based on the caterpillar of the Monarch butterfly (*Danaus plexippus*), we painted models with seven evenly spaced 0.5cm wide dorso-ventral stripes.

#### No fluorescence

As a negative control, we used one coat of transparent, non-fluorescent acrylic gloss (GOLDEN® Clear Tar Gel, medium thickness).

UV paints were applied in three coats, with a 1-minute interval between coat applications, and the clear gloss was applied in one coat due to higher viscosity. Models were manufactured the day before use in the field.

Fieldwork was carried out in the Bawsinch Nature Reserve, Edinburgh—a mixed habitat property of grassland and woodland managed by the Scottish Wildlife Trust. The woodland is dominated by Oak (*Quercus*), Birch (*Betula*), Beech, (*Fagus*), Pine (*Pinus*), and Willow (*Salix*). The site has a substantial local bird population, including Crows (*Corvus corone*), Blackbirds (*Turdus merula*), Blue Tits (*Cyanistes caeruleus*), and Great Tits (*Parus major*). Models were attached individually to tree trunks at eye-level using cyanoacrylate superglue in a continuous transect through randomly selected points in the woodland. Models were placed on sequential trees in the order *control-striped-solid* and were left in place for 26 hours before being checked for signs of predation, such as scratches or peck marks (Figure 4b). We chose trees belonging to any genus which were greater than 2m tall, living, and at least 1m distant from any other tree with a model attached. We repeated this procedure over five days (3, 18, and 21 February 2024; 2 and 7 March 2024), with 60 models (*N* = 20 per treatment group) deployed on each day (*n*_total_ = 300). We noted the identity of each tree used in the experiment to control statistically for individual-tree effects. On each day, we deployed models in a different transect, mounting the models on different individual trees each time.

We used a generalised linear mixed modelling framework in the *R* v.4.6.1 (R Core Team, 2024) package ‘lme4’ (Bates *et al*., 2015) to test whether UV fluorescence significantly influenced the probability of a model being attacked. We fitted the presence/absence of peck marks in the model as a binomial response, with fluorescence treatment group, placement tree genus, and data collection date (linear) as fixed effects, and the date of collection (factor) as a random term. Fitting date as a linear effect allowed us to determine whether there were any directional changes in the level of predation across the whole experimental period, while including it as a random intercept allowed us to control for variation between days. We excluded any model which had fallen off the placement tree from the dataset (*n*_total_ = 186), meaning that the final treatment sample sizes were as follows: *n*_control_ = 95, *n*_solid_ = 95, *n*_stripe_ = 96.

## Results

### How widespread are fluorescent markings in caterpillars?

We surveyed the preserved final instar caterpillars of 102 Lepidoptera species and found evidence for UV fluorescent colour patterns in 49 species (Figure 5; Appendix 1). We identified evidence in the literature for fluorescence in a further 18 species. Across all 67 species exhibiting fluorescence, 28 species did so in a uniform pattern, 14 in a striped pattern, and 25 with a discrete but non-striped pattern.

**Figure 5.**
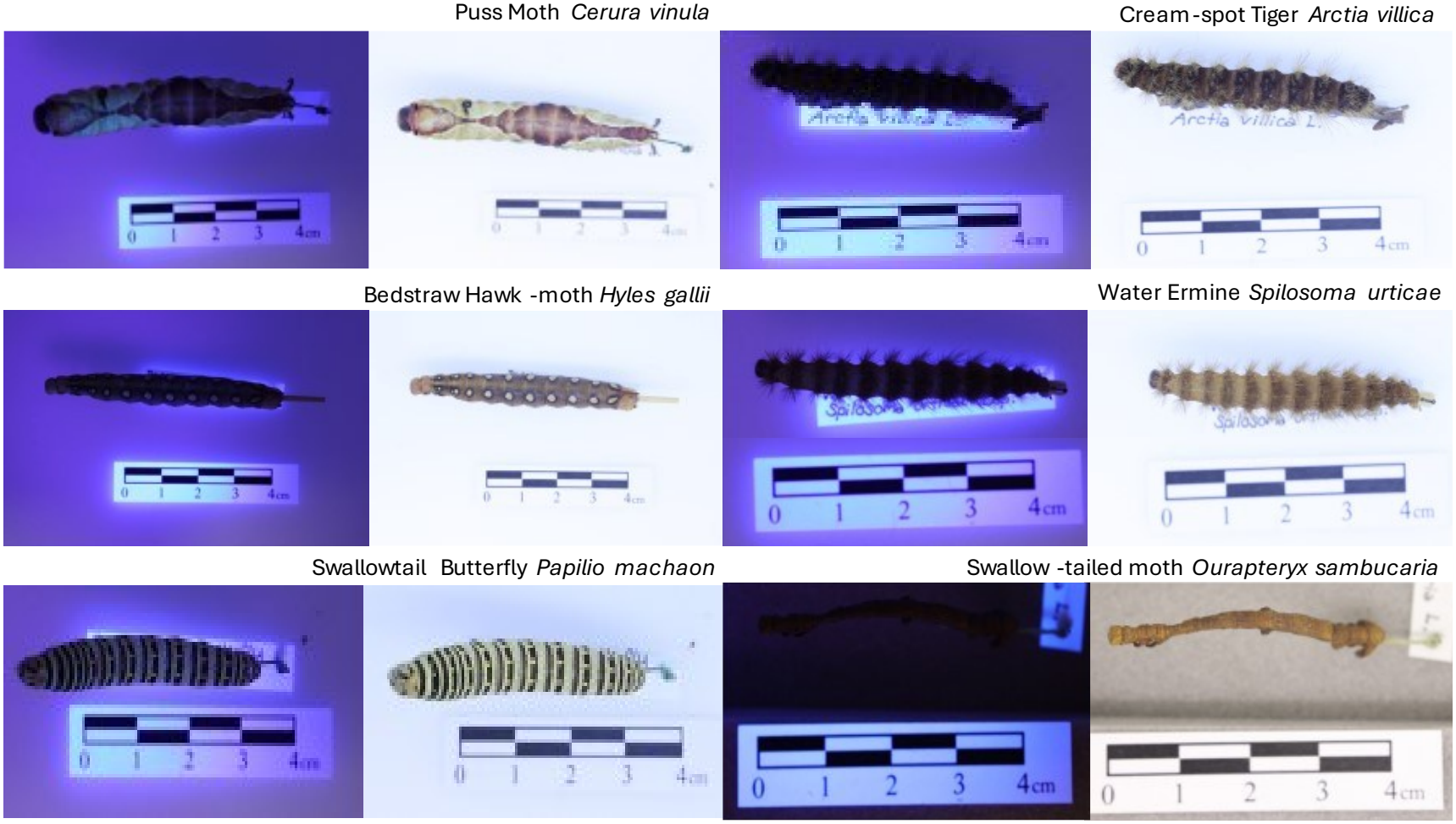
Examples of UV fluorescent and human-visible colour pattern elements in Lepidopteran caterpillars. Specimens shown under UV (395nm) and natural illumination. Discrete fluorescent patterns in the Puss Moth, Bedstraw Hawk-moth, and Swallowtail butterfly. Fluorescent markings were clearly absent in some species (e.g. Cream-spot Tiger, Water Ermine, Swallow-tailed Moth), despite variation in colouration within the human-visible spectrum under natural light. Photos © RH. Specimens provided courtesy of the National Museums Scotland.

### Is fluorescence associated with defensive traits in caterpillars?

We found no significant association between the presence of UV fluorescence and the presence of key defensive traits in caterpillars: aposematism (Estimate = 0.85, Z-value = 1.39, p-value = 0.16), crypsis (Estimate = -0.85, Z-value = -1.39, p-value = 0.16), eyespots (Estimate = 1.27, Z-value = 0.69, p-value = 0.48), hairs (Estimate = 0.34, Z-value = 0.58, p-value = 0.56), and spines (Estimate = 1.19, Z-value = 1.65, p-value = 0.09) (Figure 6; Table 1). However, we detected a strong phylogenetic signal in each model (Table 1), suggesting that the presence of UV fluorescent patterning is strongly phylogenetically conserved—that is to say, variation in the distribution of this trait among species is heavily structured by phylogeny. This aligns with the trends suggested by a simple visual inspection of the distribution of the trait across the taxonomy-based phylogeny we employed (Figure S1).

**Table 1.**
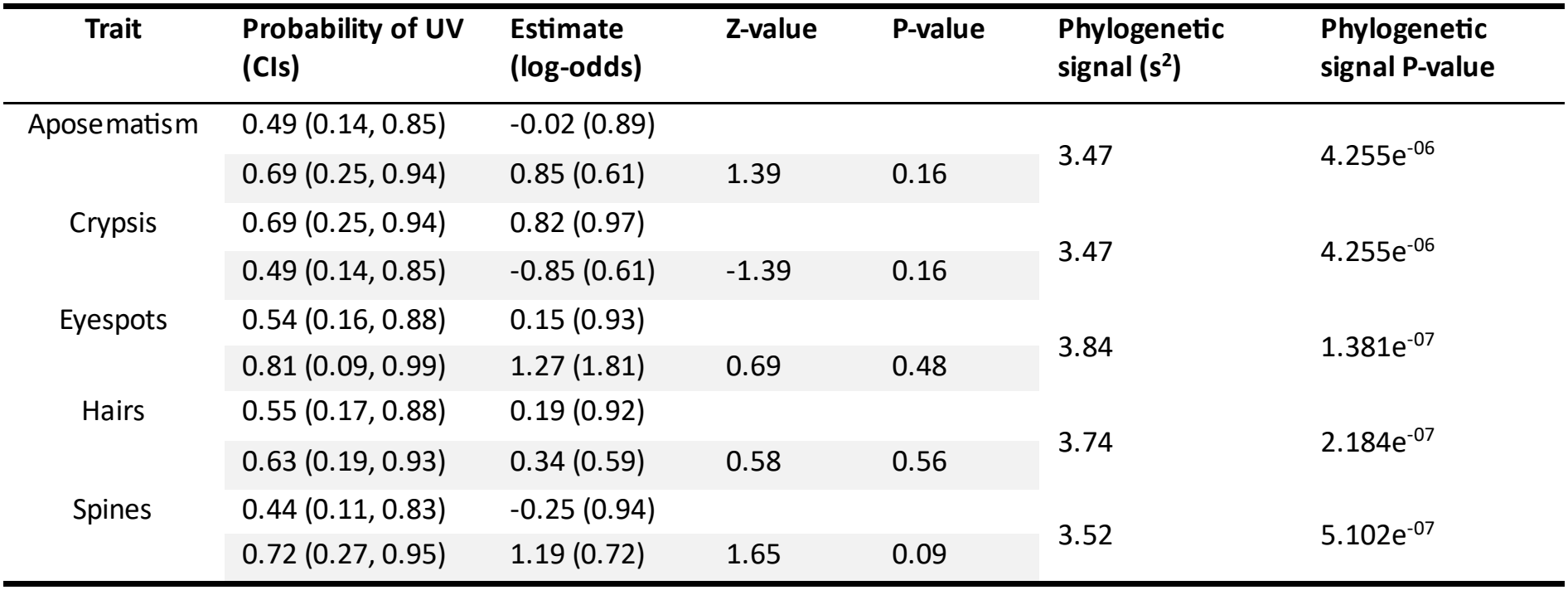
Association of UV fluorescent markings with the presence and absence of five major anti-predator traits. Probability of UV fluorescence occurring is shown when trait is absent (white rows) and when present (grey rows). Model estimates are of intercept (baseline estimate when trait is absent) and the effect of trait presence (the difference measured against the baseline). Z-values and P-values are of the difference between trait absence and presence. No trait shows a significant association among the taxa surveyed (*n* = 120), controlling for phylogenetic relatedness. Phylogenetic signal shows the variance explained by relatedness, after controlling for the explanatory variable. Binomial PGLMM model.

**Figure 6.**
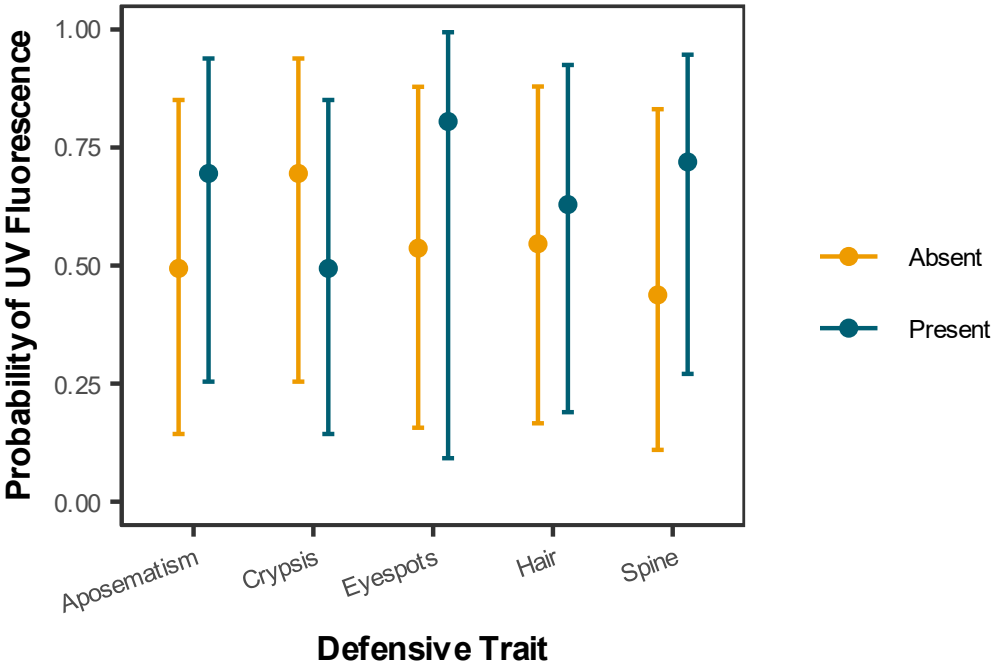
Comparative analysis of UV fluorescence and defensive traits. Estimated probability (with 95% confidence intervals) of UV fluorescence co-occurring in caterpillars with other defensive traits, after accounting for similarity due to phylogenetic relatedness (*n* = 120 spp.).

### Can fluorescent markings on caterpillars affect predatory behaviour by birds?

We found that both the solid and striped UV fluorescent models were less likely to be pecked compared with the negative, non-fluorescent control group (GLMM Binomial; Solid *z* = -4.546, *p* = 5.460e^-06^; Stripe *z* = -3.646, *p* = 0.000266) (Figure 7; Table 2). However, we found no difference in the probability that the solid or striped fluorescent models would be pecked (*z* = 1.067, *p* = 0.286). A total of 72 (76%) of the control models were pecked relative to 41 (43%) of the solid fluorescent models and 48 (50%) of the striped fluorescent models.

**Table 2.** Effect of UV fluorescent colour patterns on artificial ‘caterpillar’ model attack rate. Probability of attack estimates are shown for each colour pattern treatment, as well as the change in attack rate for each treatment group over time in the experiment (‘day’). There was no significant difference in probability of attack when models were placed on the bark of different species of tree, with different visual properties. Binomial GLMM model, with * indicating statistical significance where P < 0.01.

|  | **Term** | **Estimate** | **Z-value** | **P-value** |
|---|---|---|---|---|
| ΔP(attack) across UV fluorescent treatments | Control | 0.517 | 0.123 | 0.902 |
|  | Stripe | 0.243 | -3.646 | 0.000266 * |
|  | Solid | 0.190 | -4.546 | 5.460e<sup>-06</sup> * |
| ΔP(attack) across time per treatment | Control*day | 0.543 | 0.829 | 0.407 |
|  | Solid*day | 0.499 | -0.736 | 0.462 |
|  | Stripe*day | 0.579 | 0.614 | 0.539 |
| ΔP(attack) across tree species | Beech | 0.517 | -1.217 | 0.224 |
|  | Birch | 0.632 | 1.217 | 0.224 |
|  | Oak | 0.717 | 2.073 | 0.038 |
|  | Pine | 0.807 | 3.216 | 0.001 |
|  | Willow | 0.432 | -0.325 | 0.745 |

**Figure 7.**
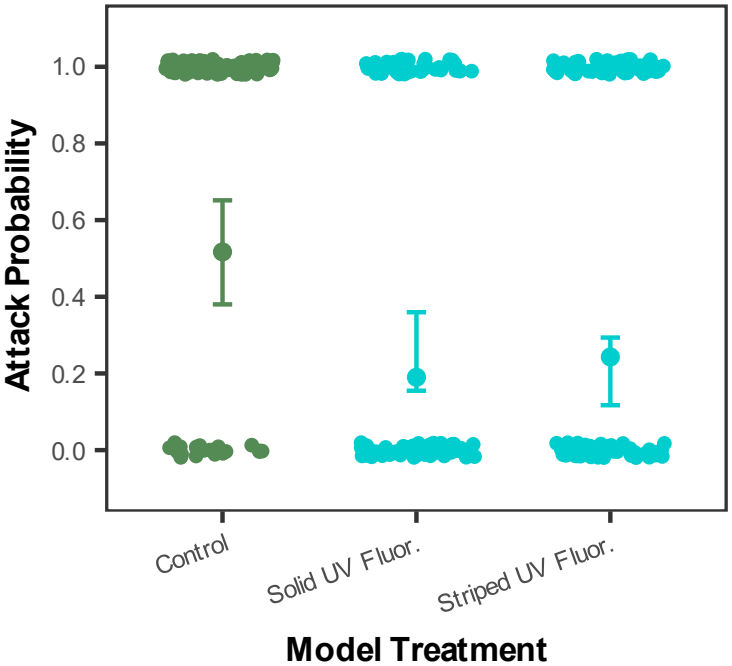
Effects of prey UV fluorescence on predator behaviour. Attack probability of caterpillar models treated with clear (‘control’) and UV fluorescent paint. Caterpillar models in the fluorescent treatments had either solid, all-over coverage, or striped alternating UV/non-UV fluorescent patterning (*n*_control_ = 95, *n*_solid_ = 95, *n*_stripe_ = 96).

Among our placement trees, models were more likely to be pecked when attached to Oak (*z =* 2.073, *p* = 0.038) and Pine (z = 3.216, *p* = 0.001) relative to the reference tree genus (Beech, *z* = -1.217), but there were no differences among the other genera (Table 2).

## Discussion

In the largest systematic survey of Lepidopteran larvae to-date (*n* = 102 spp.), we found novel evidence of UV fluorescent colouration in the caterpillars of 49 species (48% of those surveyed). Although previous work has identified widespread fluorescence in the wing colouration of adult butterflies and moths (Stella and Kleisner, 2022) the few previous observations of fluorescence in caterpillars (*n* = 18 spp.) were made opportunistically and are scattered throughout the literature (Moskowitz, 2017; Sourakov, 2017; Henwood, Sterling and Lewington, 2020; Czarnecki, Manderino and Parry, 2022). Combining all available trait data (*n* = 120 spp.), we show that there is no clear association between the presence of fluorescent colouration and key anti-predator defensive traits (aposematism, crypsis, eyespots, hairs, and spines), offering little indication as to its possible functionality. Indeed, we found strong evidence that the presence of fluorescent patterns was strongly structured by species phylogeny, suggesting that as a trait is generally conserved across clades. However, using artificial model caterpillars, we also show that UV fluorescent colour patterns can reduce predation by birds relative to non-fluorescent colouration. This demonstrates the clear potential for UV fluorescence to fulfil an important—but hitherto largely unrecognised—role in altering predator behaviour, though the mechanism through which this effect operates remains unclear.

Fluorescent colouration is a striking visual phenomenon that has long captured the imagination of observers. And yet, the question of whether it serves a significant (or any) ecological role has never been satisfactorily answered. For example, as a phenomenon, it is typically demonstrated in a dark environment where light of the appropriate excitation wavelength is shone on the fluorescent tissue, prompting emission of longer-wavelength light. One of the most familiar examples is where UV lights are shone on scorpions in a dimly lit environment. The emitted light appears bright because it is dark, with little ambient light of that same wavelength. However, in broad daylight (which certainly *contains* light at the appropriate excitation wavelength), the emitted light will largely be drowned out by the generally high levels of ambient illumination in other parts of the spectrum. That is to say: a scorpion viewed in daylight is indeed fluorescing, but the characteristic fluorescent glow is not visible to the human eye because of the otherwise high levels of ambient light. Clearly, fluorescent colouration can only serve a signalling function in very particular circumstances.

Marshall and Johnsen (2017) outline five criteria for identifying “ecologically significant” fluorescence—i.e., fluorescence that could feasibly play a role in intra- and inter-specific signalling. These are: (*i*) a fluorescent compound is present at a visible location; (*ii*) the excitation and emission wavelengths of the fluorescent tissue are visually relevant for the species involved and, particularly, (*iii*) that the potential viewers have a close spectral sensitivity to the emitted light wavelength; (*iv*) that the fluorescence is relevant in the natural lighting conditions under which the pattern is likely to be viewed; and, (*v*) that the receiver exhibits visual behaviours that could rely on or be influenced by perception of the fluorescent pattern. A fluorescent pattern can therefore be visually relevant even in daylight—though it may still not be noticeable for a human observer—if it is brighter in its emission than the background illumination in a part of the spectrum to which a perceiving organism is particularly visually sensitive. Equally, a fluorescent pattern can be visually relevant even if it emits only weakly in one part of the spectrum but is likely to be viewed under dim lighting conditions, or if the emission wavelength contrasts particularly with the ambient environment.

From the significant difference in attack rate we find among our model prey treatment groups, the predating birds clearly perceived the non-UV fluorescing and UV fluorescing forms as visually distinct enough to discriminate between them in a natural environment, and in the course of natural foraging behaviour. Indeed, these findings align with previous work which found that removing discrete UV fluorescent markings increased predation rates on artificial prey modelled after the larvae of the Polyphemus Moth *Antheraea polyphemus* (Czarnecki *et al*., 2022). The fact that both the solid and striped fluorescing forms in our experiment were subject to reduced attack rates could suggest either that UV fluorescence serves a widespread aposematic function in nature—to the extent that it deters a naïve predator by default—or that the fluorescence itself was so conspicuous and/or novel relative to the background environment that it induced a neophobic response. In either case, though viewed under ambient illumination in a woodland environment, both forms were visually perceptible and distinguishable to natural predators.

If the reduced attack rate on UV fluorescent models was due to neophobia then this response must have persisted despite extended exposure over many days, because we observed no change in attack rate over the duration of the experiment (Table 2). In addition, non-UV fluorescent models were attacked at a higher rate (Figure 7), despite being visually identical in all other respects. Equally, if fluorescence served a widespread aposematic function in caterpillars, we might expect it to be associated with aposematic colours in the human-visible portion of the spectrum, or as an advertisement embellishing anti-predator morphological structures. For example, the caterpillar of the Pale Tussock *Calliteara pudibunda* has full body fluorescence contrasting with non-fluorescent irritant hairs (Figure 2) (Henwood, Sterling and Lewington, 2020). However, in our phylogenetic analysis, we find that UV fluorescent pattern elements show no significant association with a range of morphological anti-predator defences, but are in fact highly conserved across taxa. Aposematic markings are also highly phylogenetically conserved in the Lepidoptera (Areekul and Quicke, 2006), as are UV fluorescent markings in passerine birds (He *et al*., 2022).

Different anti-predator mechanisms can operate concurrently (Tullberg, Merilaita and Wiklund, 2005; Stevens, 2007), such that in reality UV fluorescence may act as part of a complex interplay of cryptic and aposematic patterning. In this case, it may be overly simplistic to expect clear associations among mechanisms. In interpreting the results of our phylogenetic analysis, it is also worth noting that, because we surveyed preserved specimens, the taxonomic scope is limited by the applicability of the ‘blowing’ method (Scudder, 1874; Hammond, 1960) of preservation to larger species, and by the fact that collections are necessarily biased towards charismatic species of particular interest to collectors. For example, the Geometridae are particularly heavily represented in our dataset.

To understand the full extent of the taxonomic distribution of UV fluorescent patterns, and to unpick their functional associations, further work is needed from both an experimental and comparative perspective, encompassing a broad ecological picture. For example, our study focused largely on passerine birds as caterpillar predators in temperate woodland environments. However, parasitoid wasps are common visual predators of caterpillars and have been shown to use chromatic information while hunting (Desouhant *et al*., 2010). Since many parasitoid wasps are also visually sensitive to UV wavelengths (Brown *et al*., 1998), fluorescent caterpillar patterns may also act as signals aimed at this group. Quite apart from their interest as a biological curiosity, we believe there is clearly the potential for UV fluorescent colouration to have hitherto unrecognised—and potentially widespread and significant—signalling functionality, in the Lepidoptera and beyond.

## Acknowledgements

We would like to thank the National Museums Scotland, and especially Milo Phillips, Ashleigh Whiffin, and Dr Vladimir Blagoderov for facilitating access to the museum collections and for their help when handling specimens and using the photography equipment. We would also like to thank Mike Dye for providing us with laboratory equipment for our field experiment and for access to the University of Edinburgh Natural History Collections during pilot work, and Professor Graham Stone for his discussions and feedback on early manuscript drafts. Finally, we would like to thank the Scottish Wildlife Trust for allowing access to the Bawsinch Nature Reserve for fieldwork.

## Author contributions

RH conceived the study and carried out the experiments. JCW and MBVB contributed to conceptual development and guided the statistical analysis. RH and JCW both contributing substantially to writing and editing.

## Data availability

Data and code needed to reproduce the results of this study are archived at https://github.com/RhoslynH/UV-Fluorescence.git.

## SUPPLEMENTARY MATERIAL

**Table S1.** Trait data collection methodology and sources. We assessed preserved caterpillar specimens for UV fluorescent colouration (exhibited as uniform, discrete, or striped patterns), using the National Museums of Scotland Collection. We also compiled presence/absence data for a range of other major anti-predator defensive traits from the literature (Henwood, Sterling and Lewington, 2020).

| **Trait Type** | **What We Recorded** |
|---|---|
| UV fluorescent pattern | *Overall Presence*: any area of a specimen’s body fluorescing under UV blacklight. |
|  | *Marking Uniform?*: UV fluorescent marking with no areas of non-UV fluorescent disrupting it. |
|  | *Marking Discrete?*: UV fluorescent pattern disrupted by areas of non-UV fluorescence. |
|  | *Marking Striped?*: discrete UV fluorescent pattern consisting of UV bands circling the body. |
| Other defensive colour pattern or trait | *Aposematism*: markings in human-visible spectrum with conspicuous colours or proximate contrasting colours (e.g. red/black, black/yellow). |
|  | *Crypsis*: markings in human-visible light that increase camouflage (including masquerade, countershading, camouflage, and disruptive colouration) |
|  | *Hairs*: thread-like strand protruding from the cuticle, decreasing palatability of larvae. |
|  | *Spines*: sharp projections from cuticle of larva, wider than a hair. |
|  | *Eyespots*: pairs of black and white circular markings at one end of a larva |

**Figure S1.**
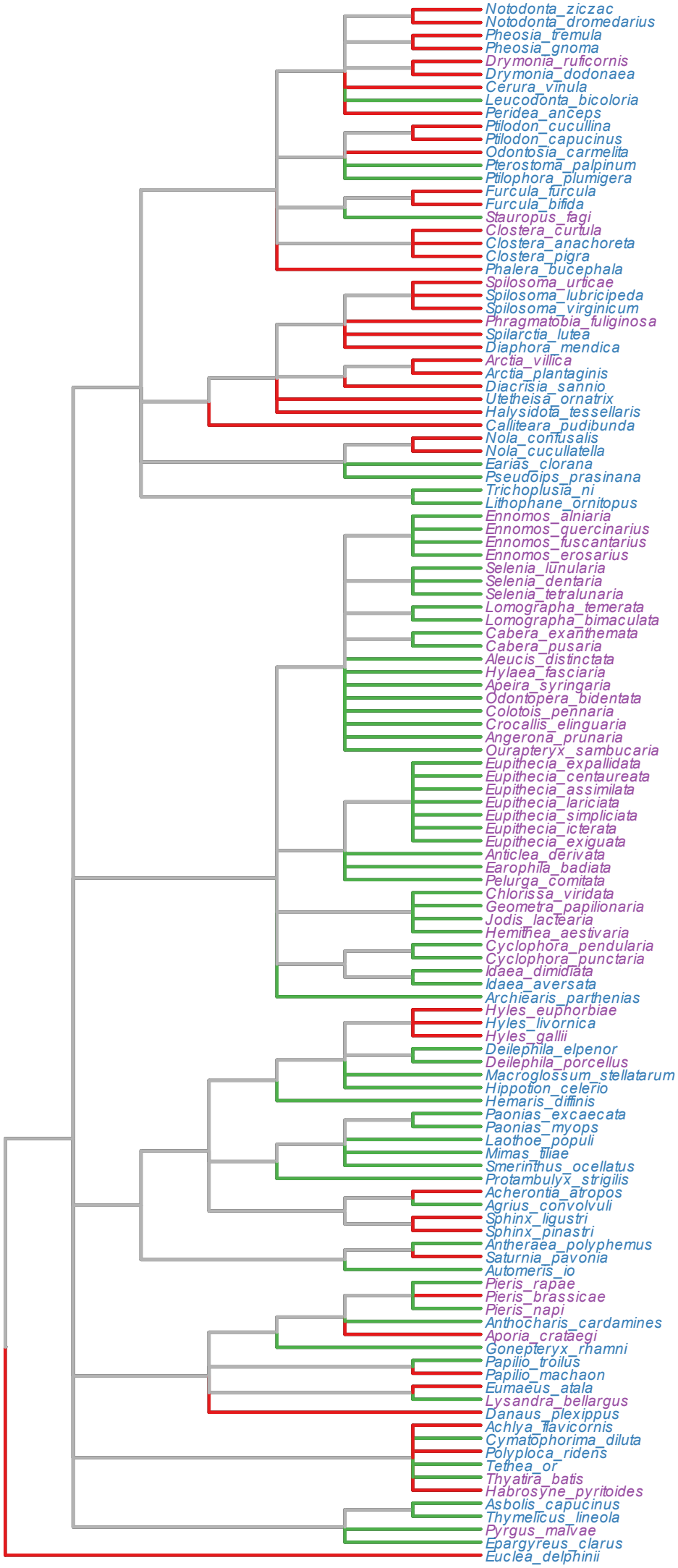
Taxonomy-based cladogram for the Lepidoptera analysed in this study. Label colours show non-UV fluorescence (purple) and UV fluorescence (blue). Branch labels show cryptic (green) and aposematic (red) taxa. Taxonomy derived from NCBI using the *R* package ‘taxize’.

