## Appendix 1 for "UV fluorescence: an overlooked component of caterpillar anti-predator defence?"

Howroyd, Weir and Bell. (2026).

**Appendix 1**

### UV Fluorescent Markings in preserved caterpillar specimens

All photographs © RH. Specimens examined courtesy of the National Museums of Scotland.

---

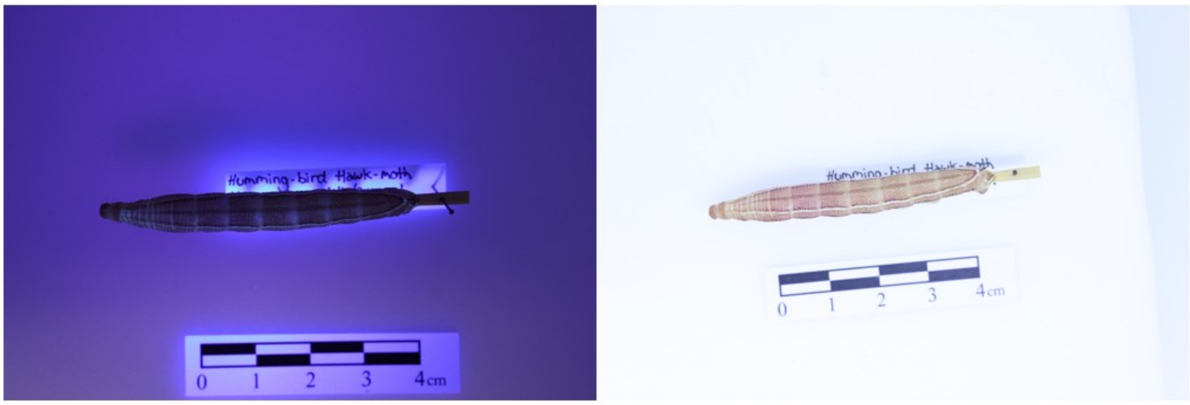


Humming-bird Hawkmoth *Macroglossum stellatarum*

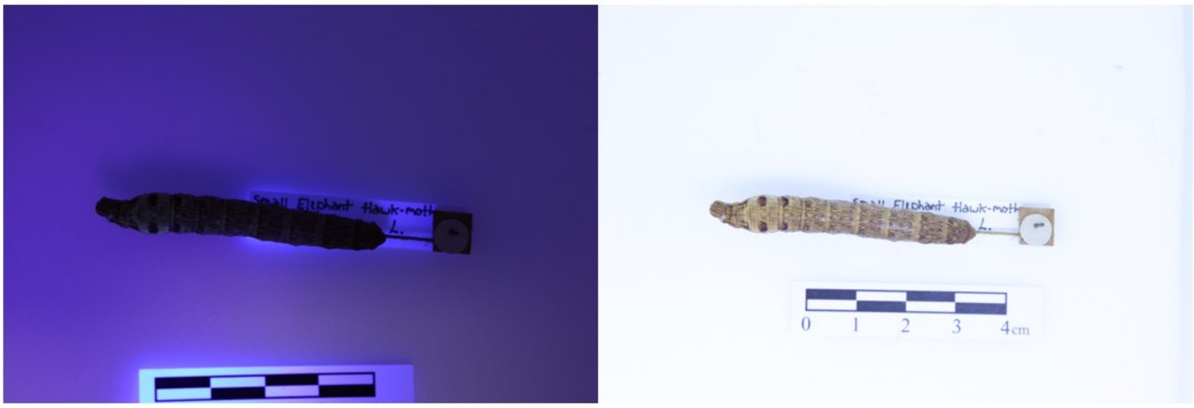


Small Elephant Hawkmoth *Deilephila porcellus*

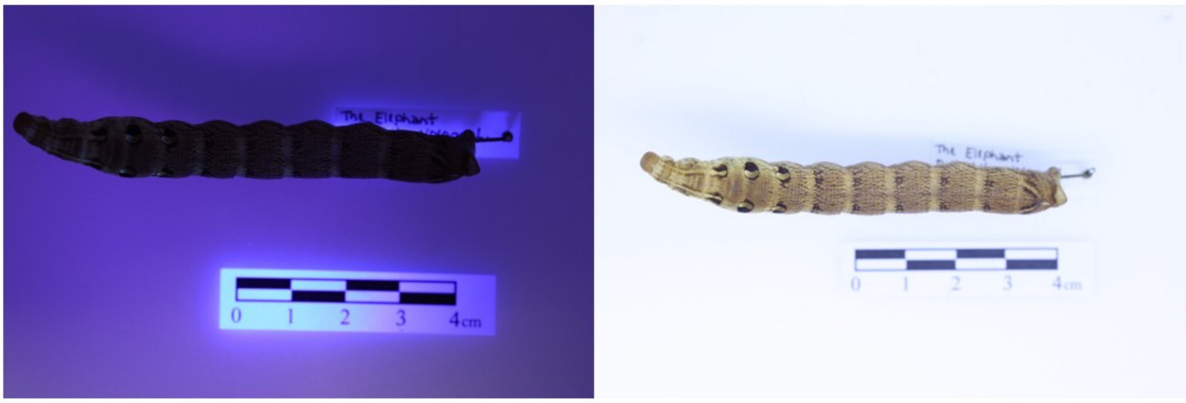


Elephant Hawkmoth *Deilephila elpenor*

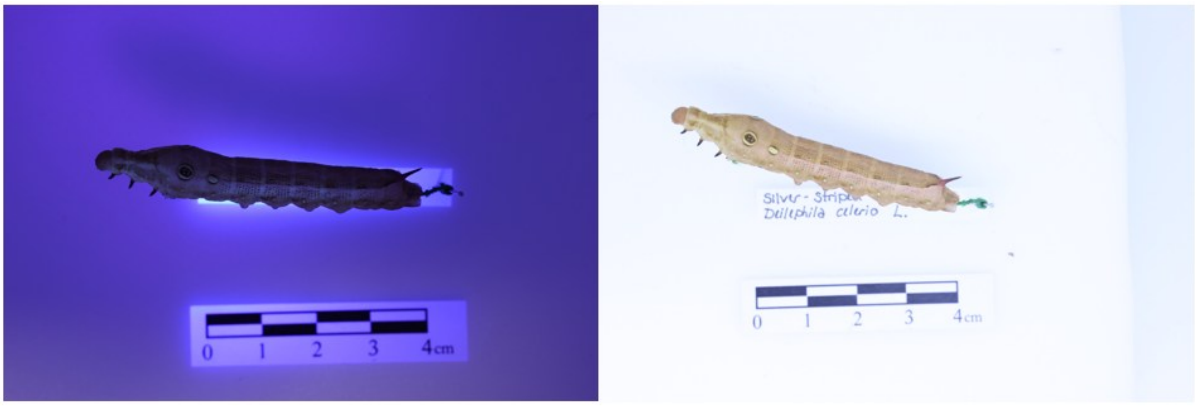


*Silver-striped Hawkmoth Hippotion Celerio*

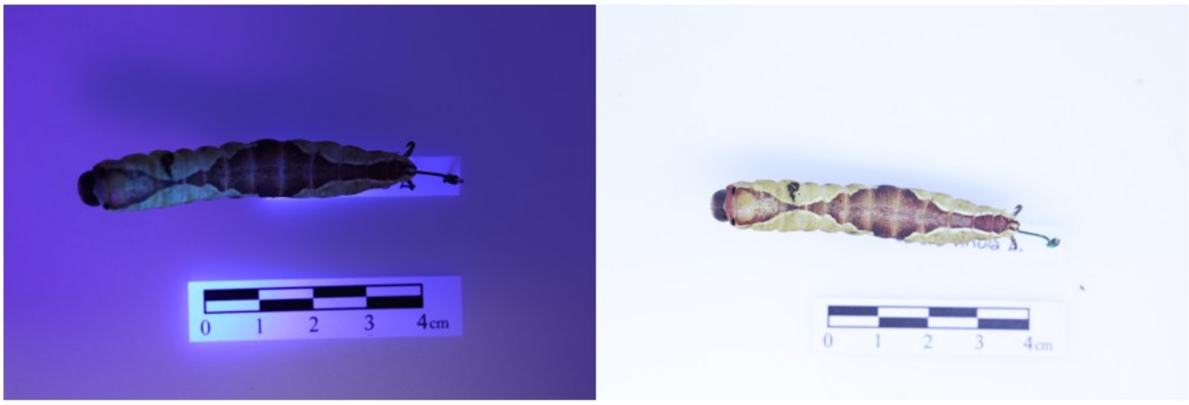


*Puss moth* Cerura vinula

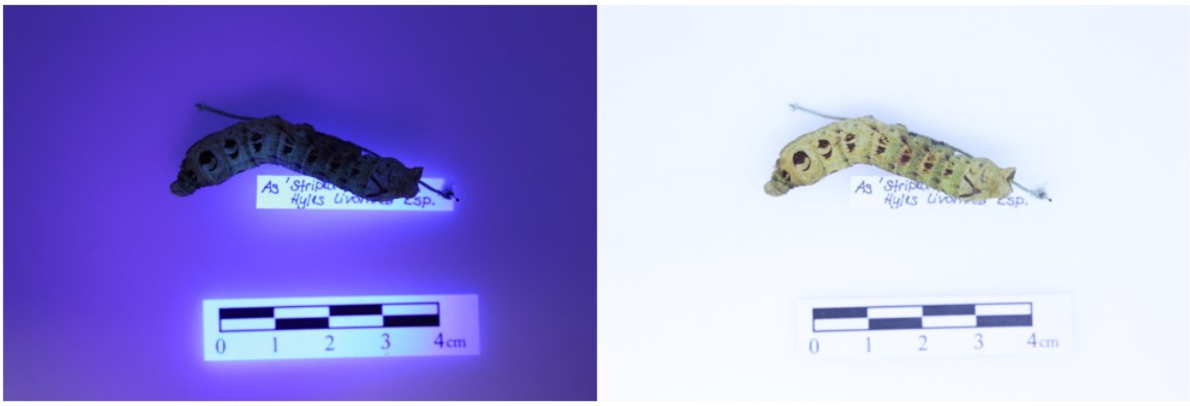


Striped Hawkmoth *Hyles livornica*

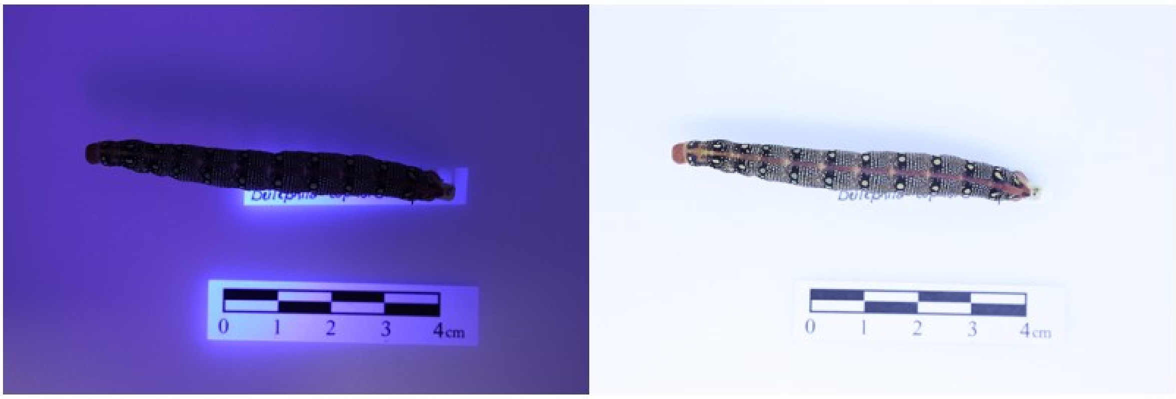


Spurge Hawkmoth *Hyles euphorbiae*

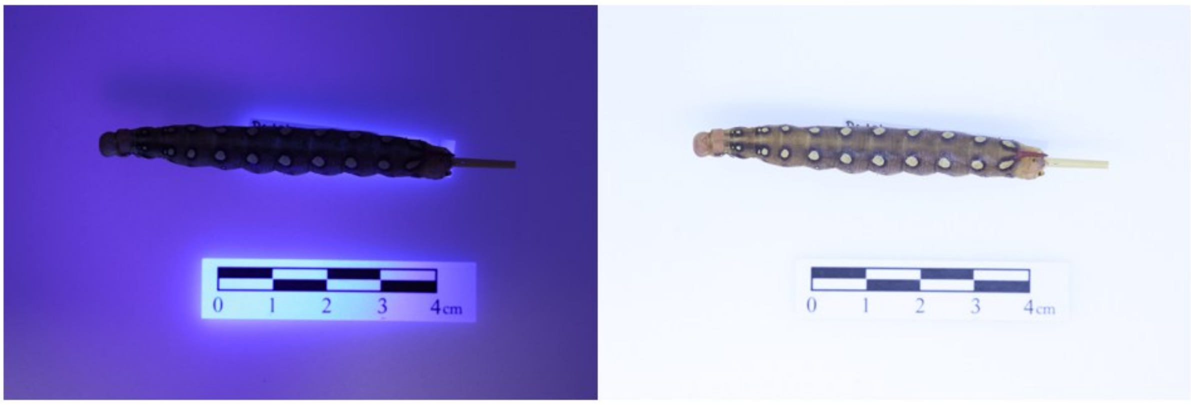


Bedstraw Hawkmoth *Hyles gallii*

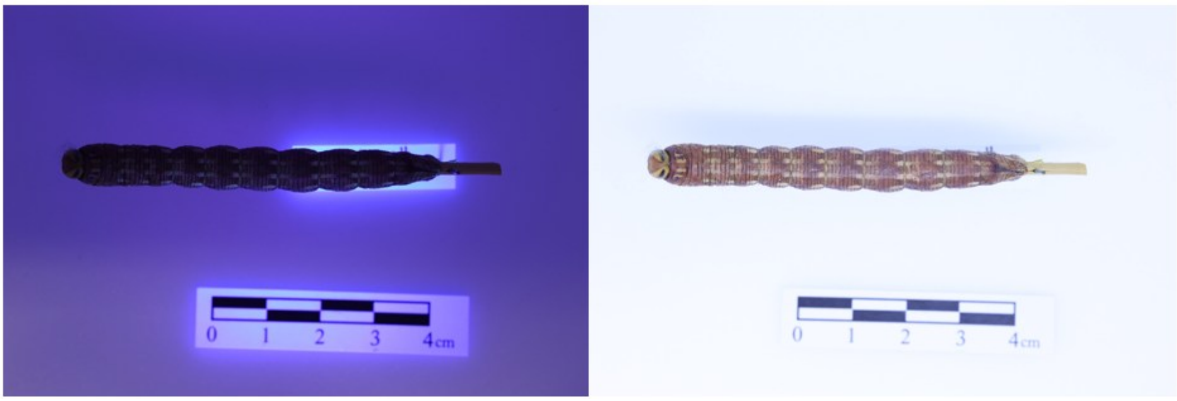


Pine Hawkmoth *Sphinx pinastri*

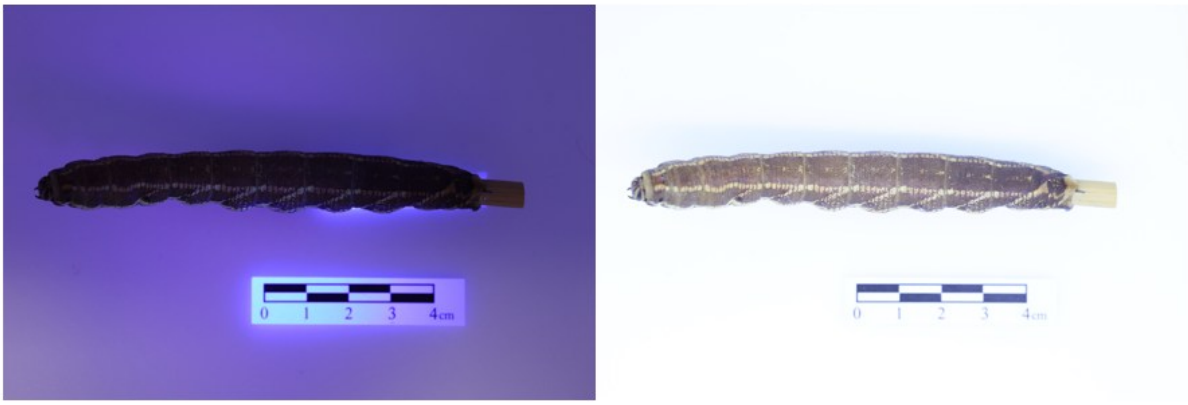


Convolvus Hawkmoth *Agrius convolvuli*

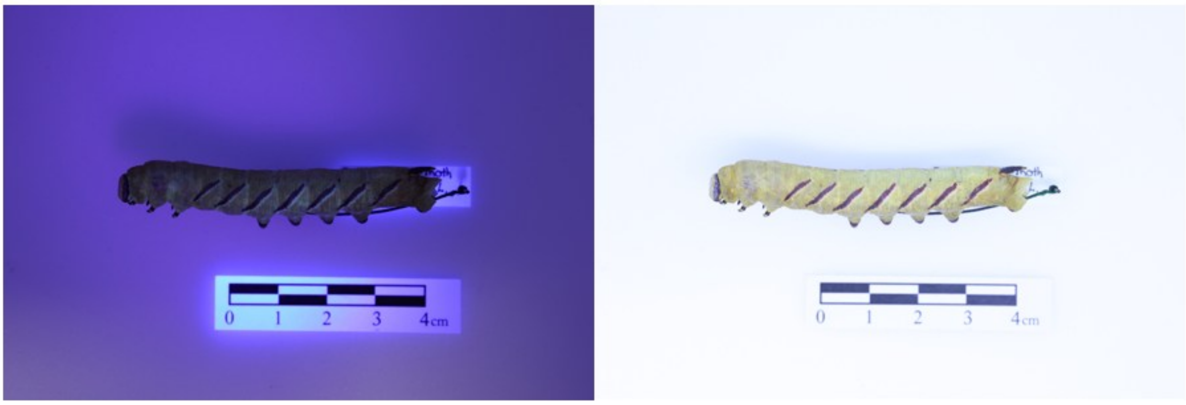


Privet Hawkmoth *Sphinx ligustri*

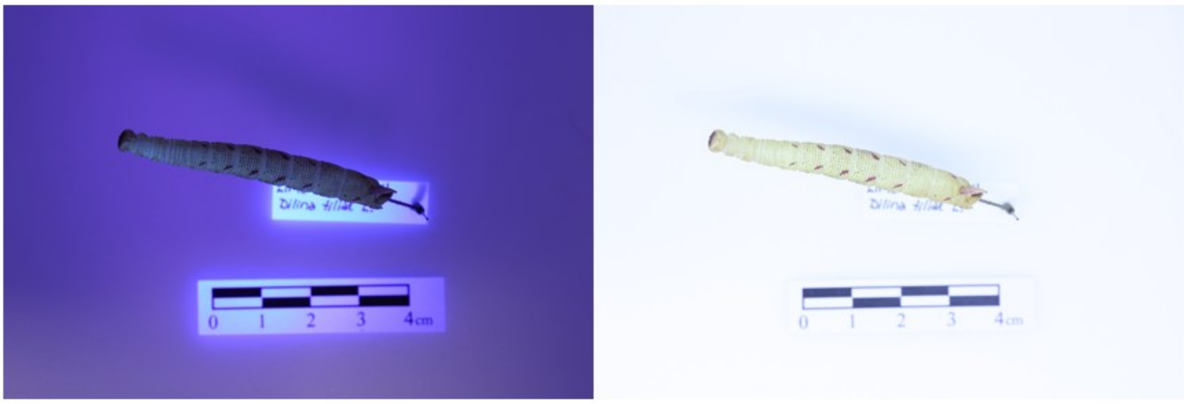


Lime Hawkmoth *Mimas tiliae*

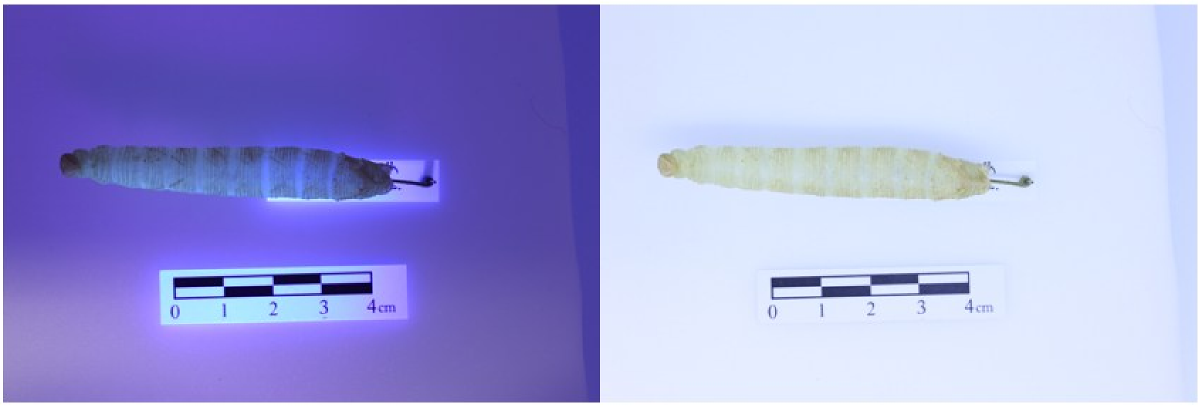


Poplar Hawkmoth *Laothoe populi*

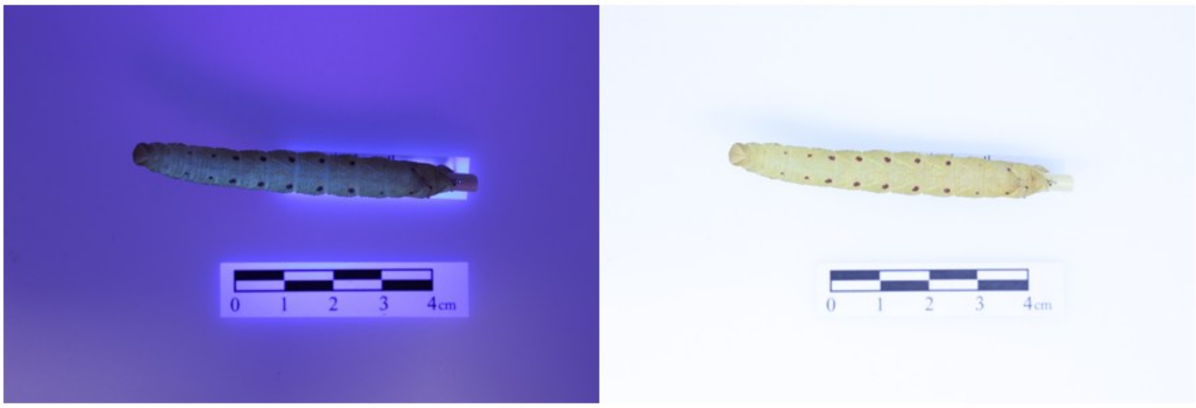


Eyed Hawkmoth *Smerinthus ocellatus*

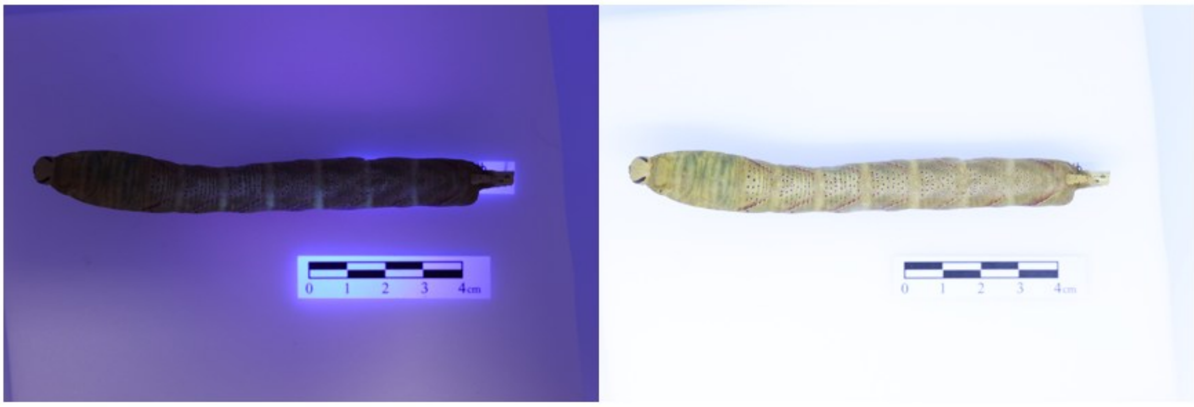


Death’s Head Hawkmoth *Acherontia atropos*

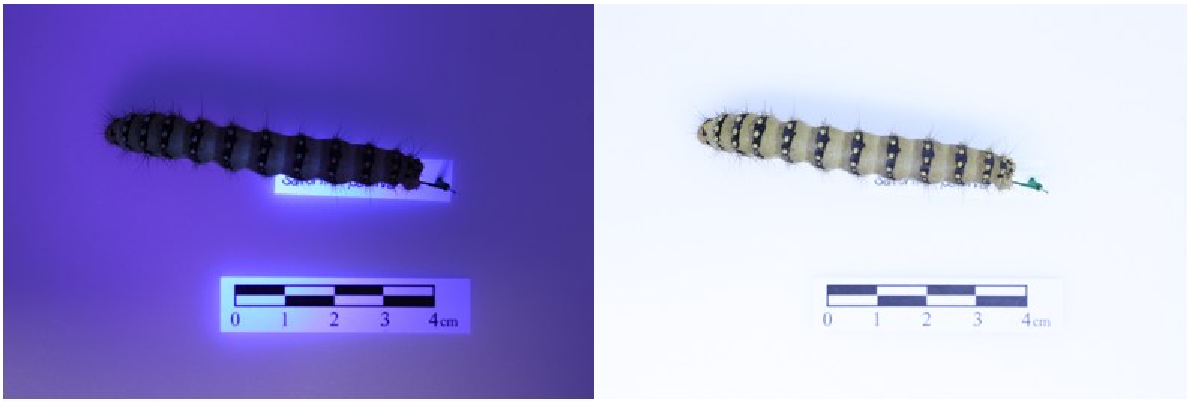


Small Emperor moth *Saturnia pavonia*

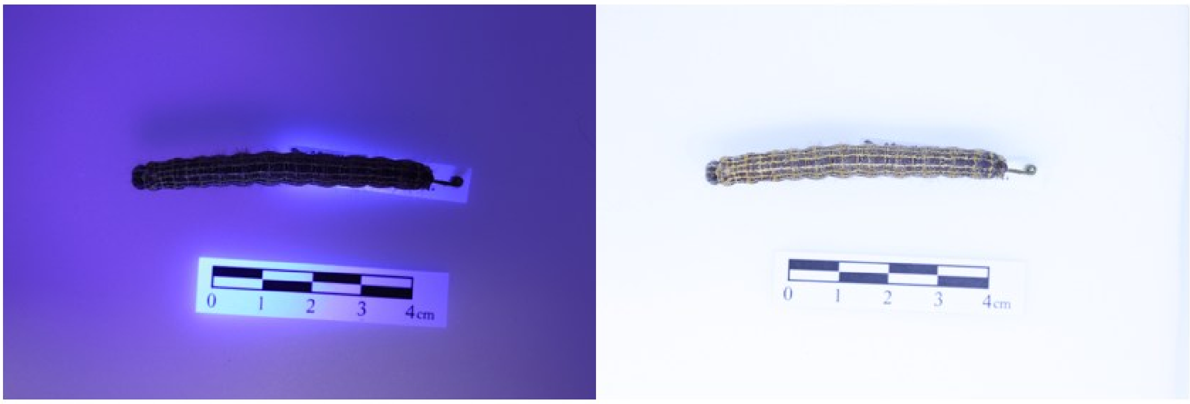


Buff Tip *Phalera bucephala*

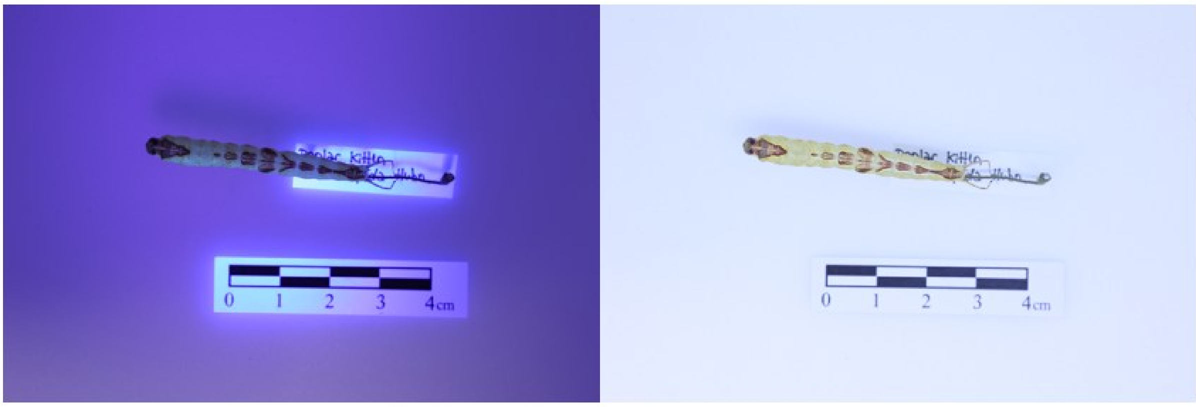


Poplar Kitten *Furcula bifida*

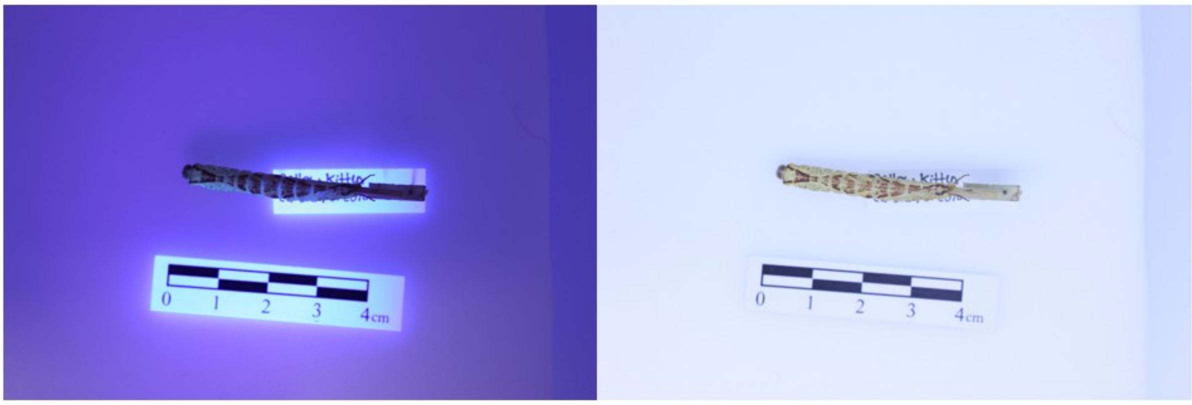


Sallow Kitten *Furcula furcula*

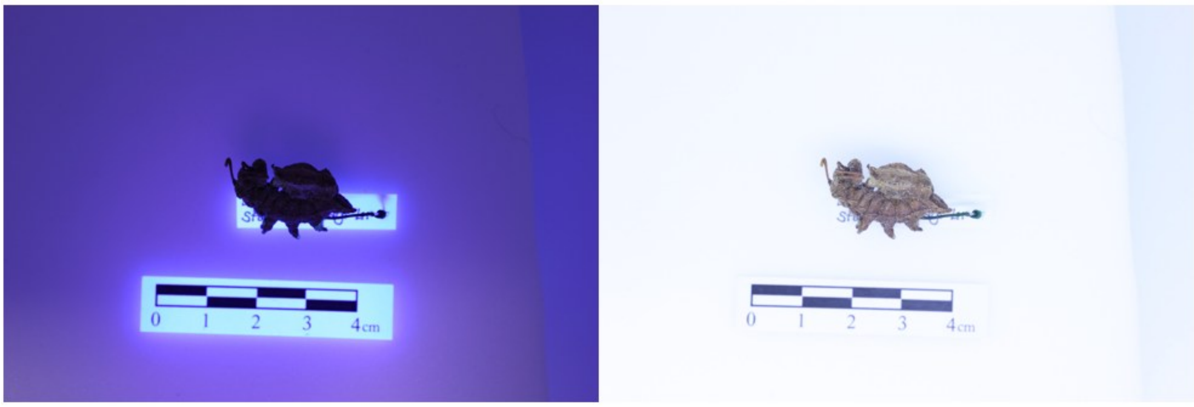


Lobster moth *Stauropus fagi*

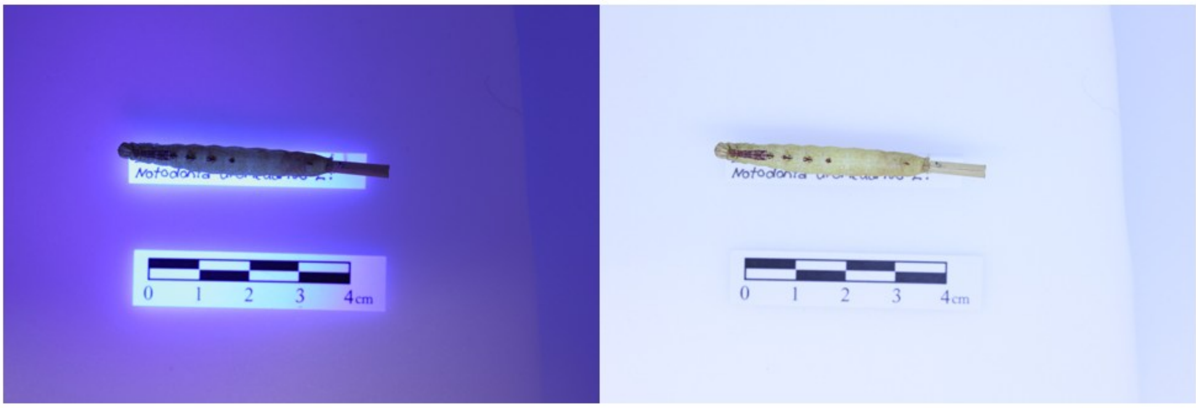


Iron Prominent *Notodonta dromedarius*

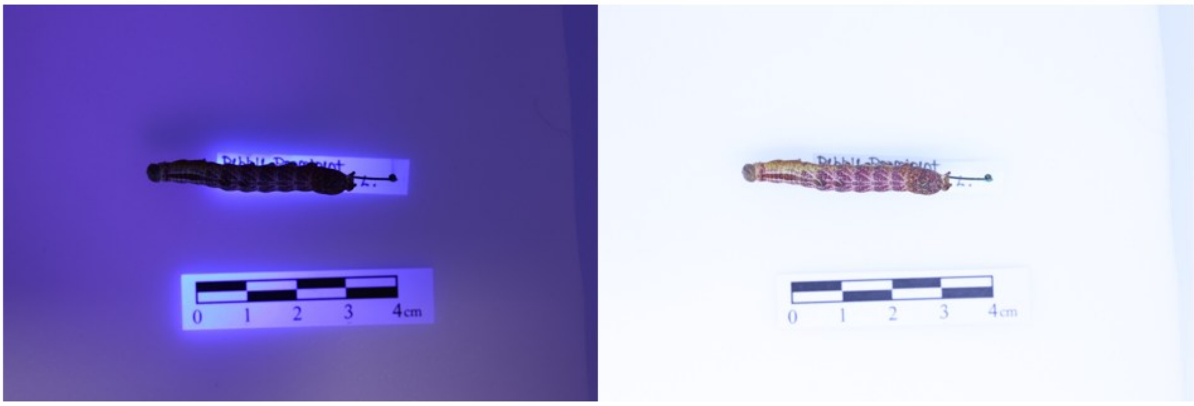


Pebble Prominent *Notodonta ziczac*

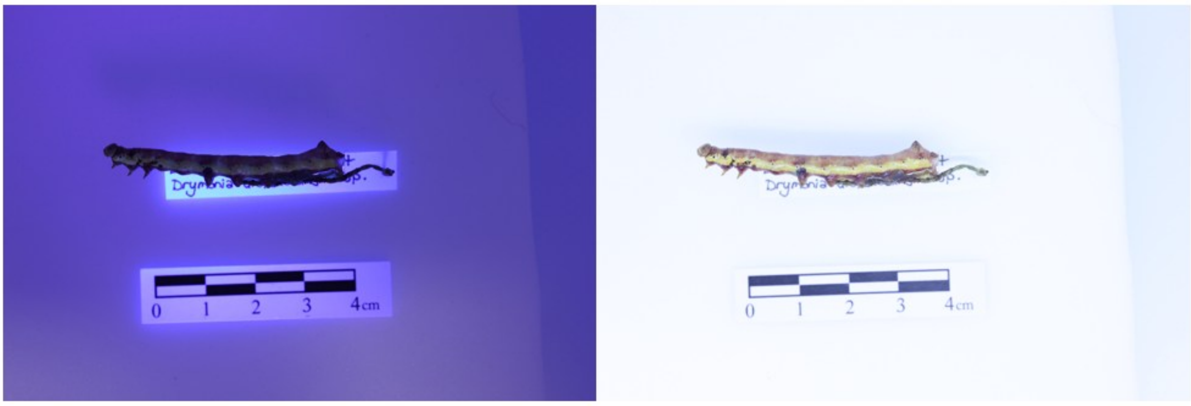


Lesser Swallow Prominent *Pheosia gnoma*

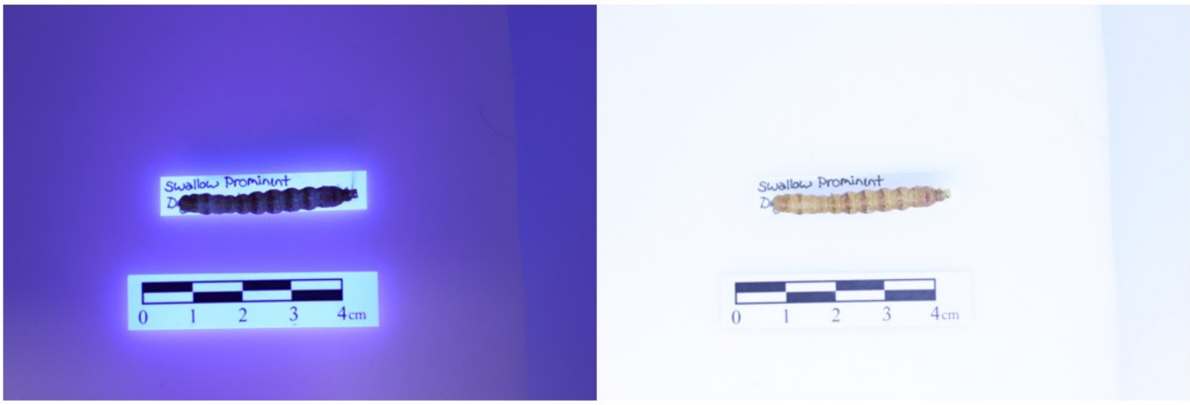


Swallow Prominent *Pheosia tremula*

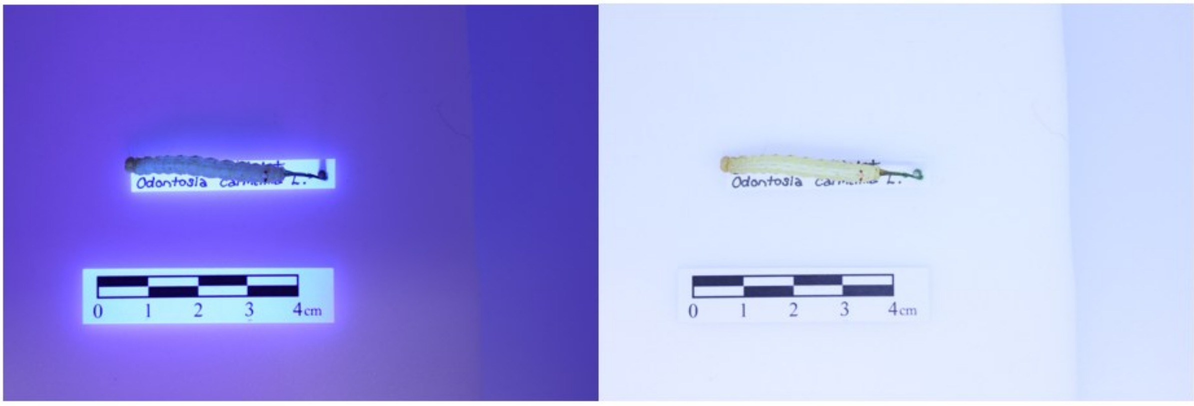


Coxcomb Prominent *Ptilodon capucina*

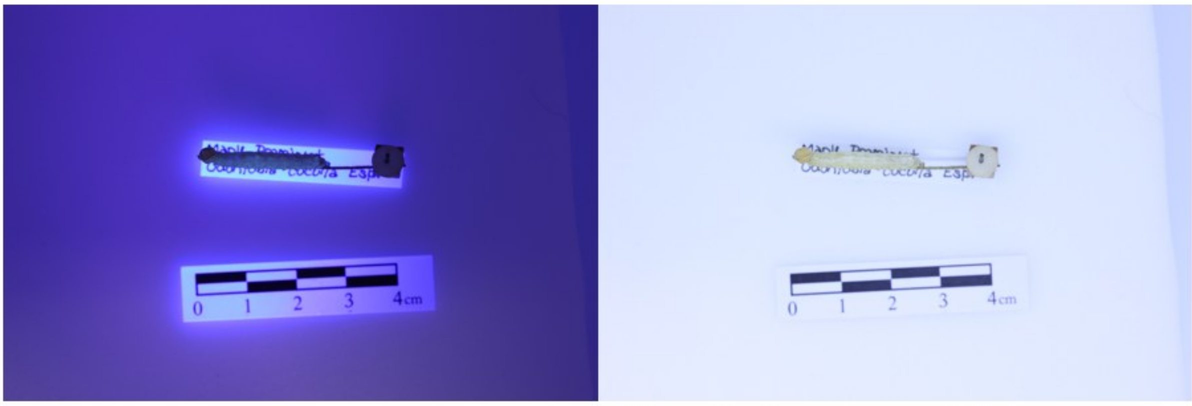


Maple Prominent *Ptilodon cucullina*

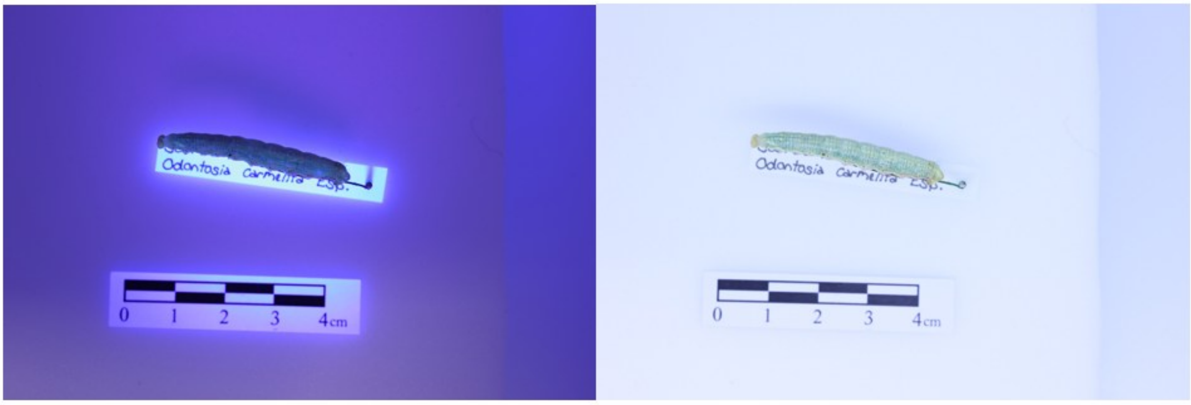


Scarce Prominent *Odontosia carmelita*

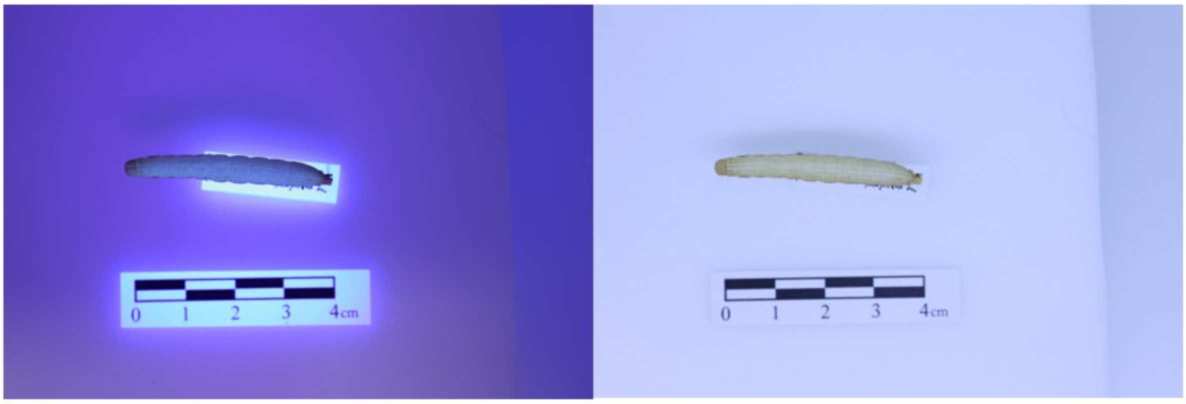


Pale Prominent *Pterostoma palpina*

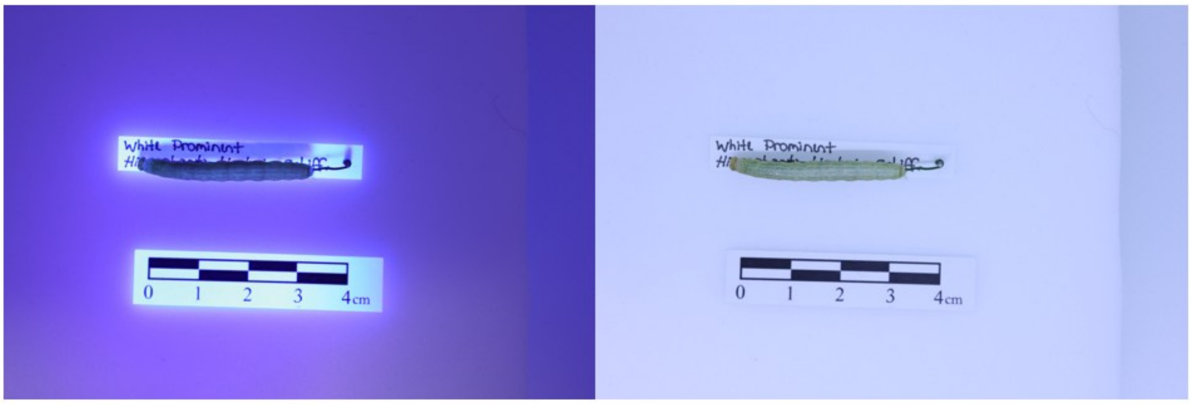


White Prominent *Leucodonta bicoloria*

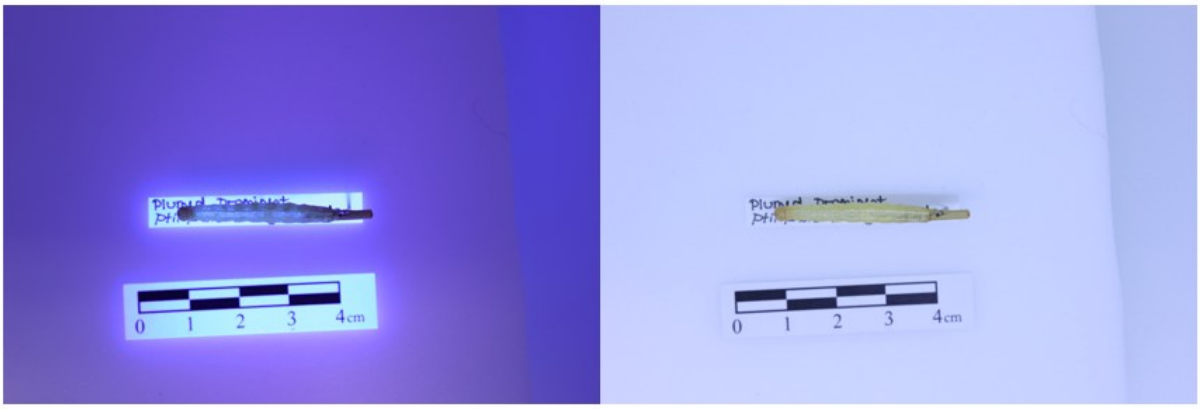


Plumed Prominent *Ptilophora plumigera*

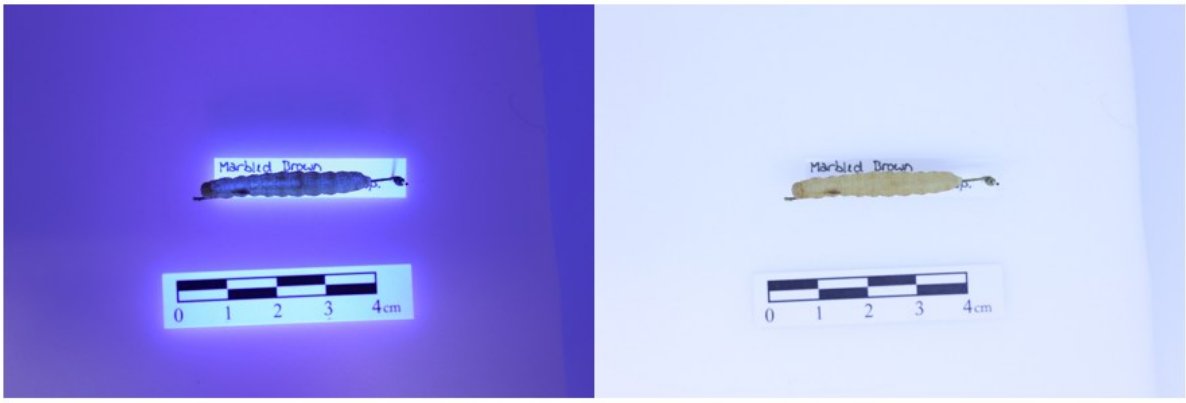


Marbled Brown *Drymonia dodonaea*

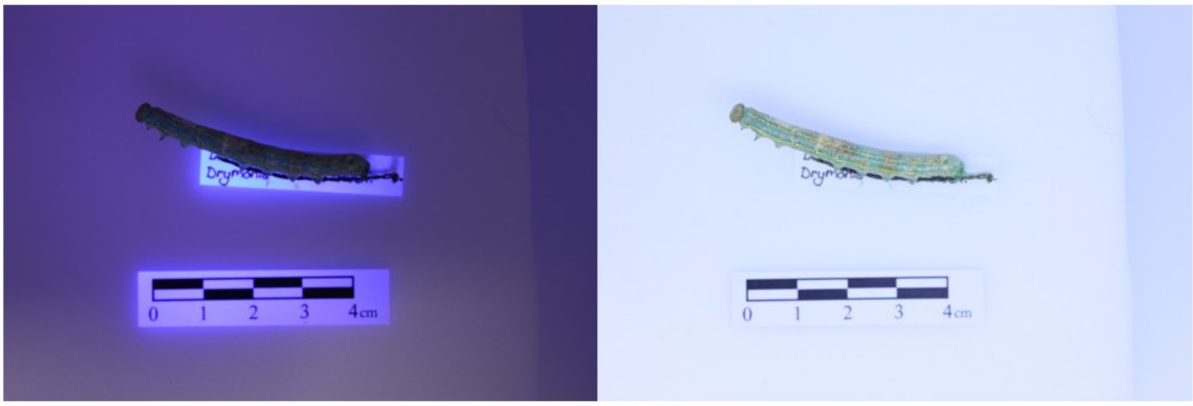


Lunar Marbled Brown *Drymonia ruficornis*

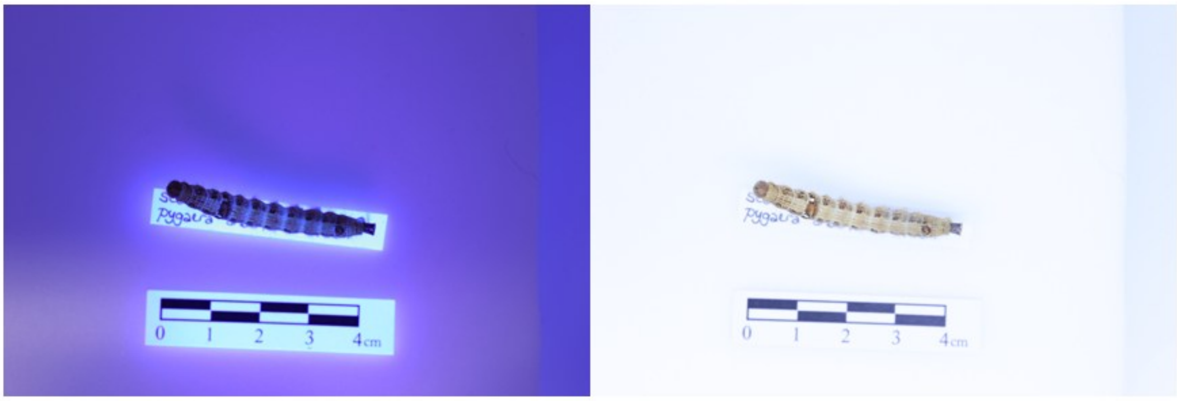


Scarce Chocolate Tip *Clostera anachoreta*

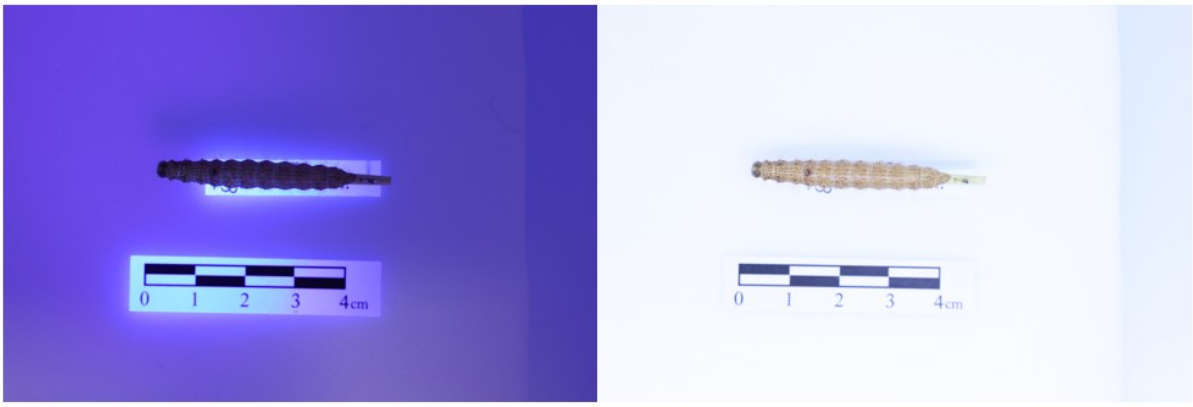


Chocolate Tip *Clostera curtula*

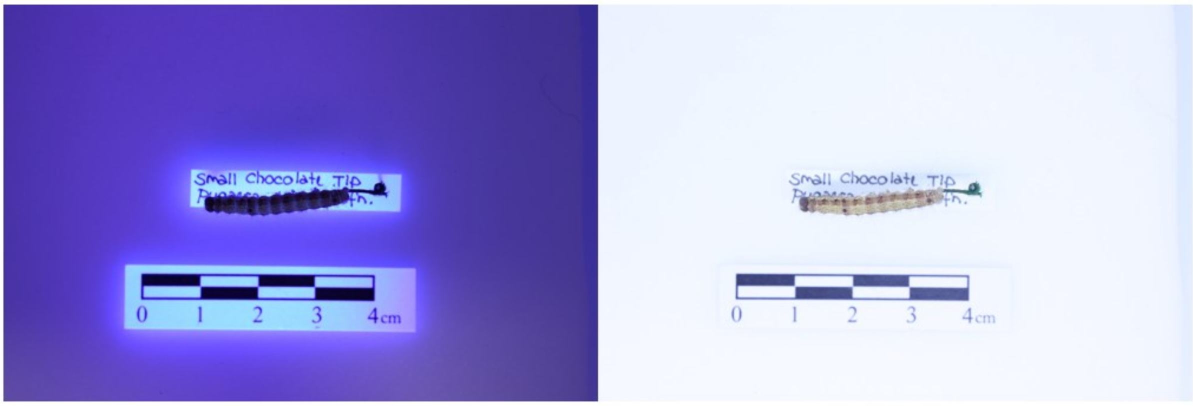


Small Chocolate Tip *Clostera pigra*

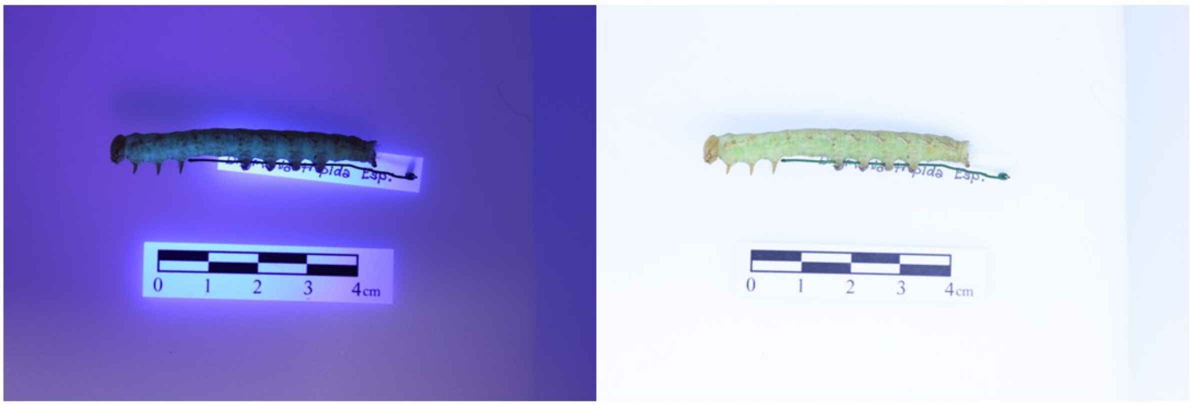


Great Prominent *Peridea anceps*

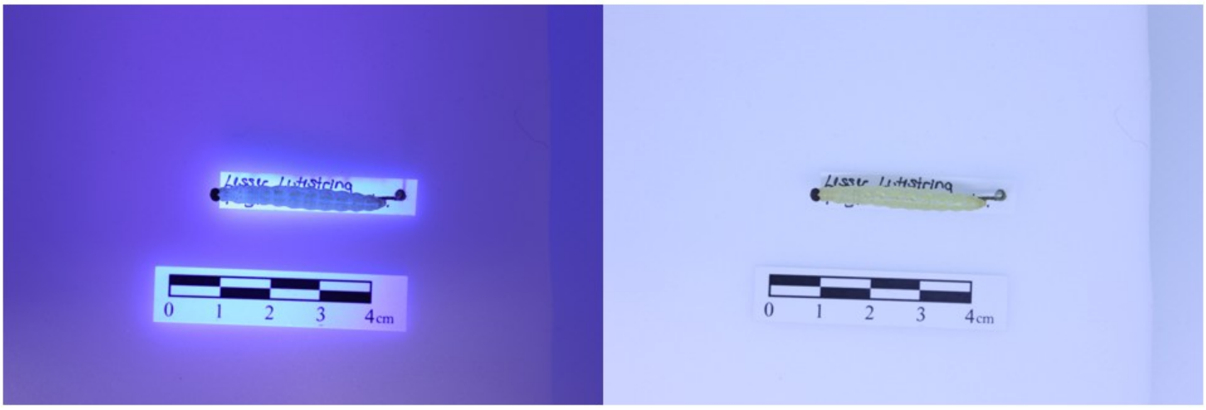


Oak Lutestring *Cymatophorina diluta*

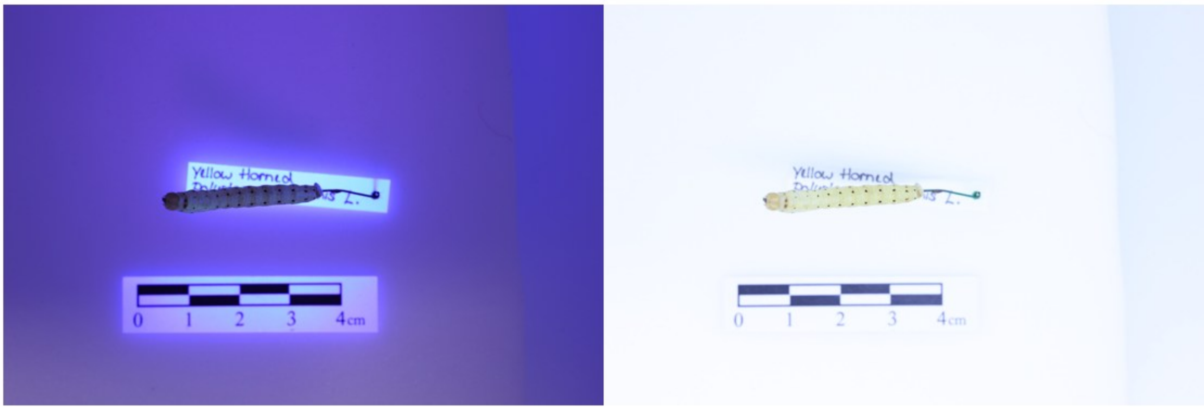


Yellow Horned *Achlya flavicornis*

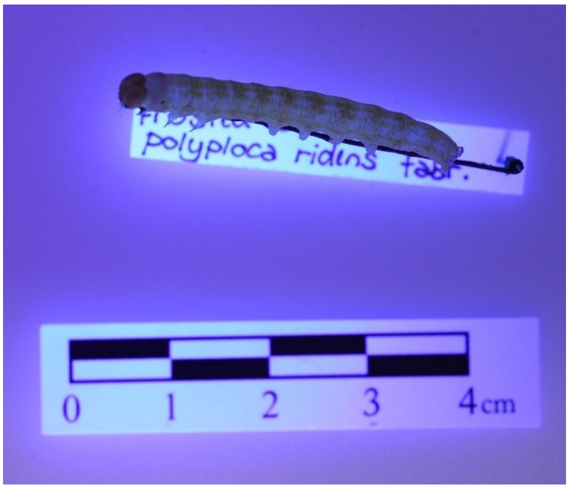


Frosted Green *Polyploca ridens*

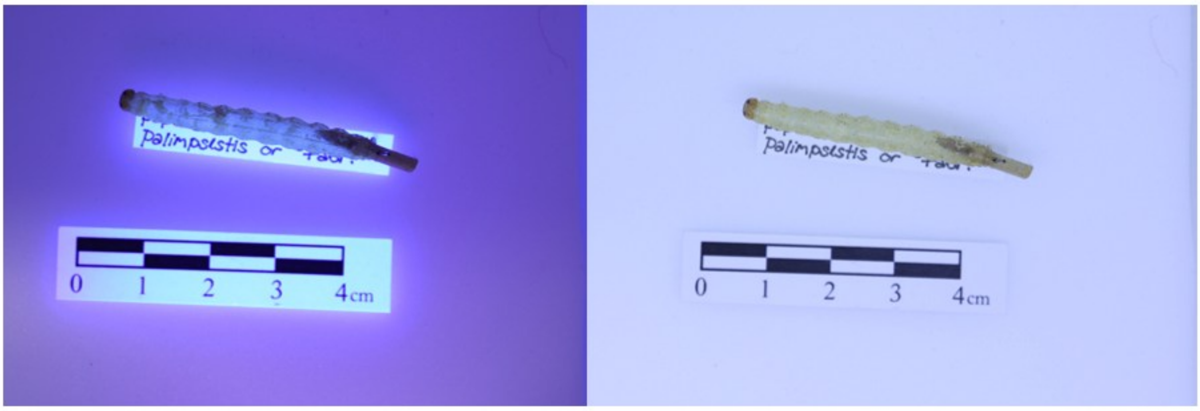


Poplar Lutestring *Tethea or*

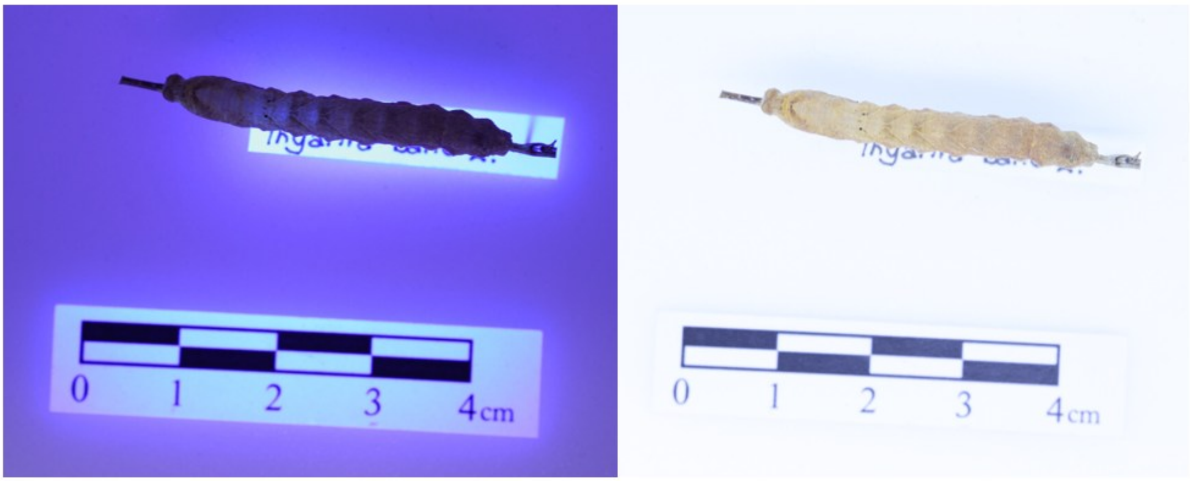


Peach Blossom *Thyatira batis*

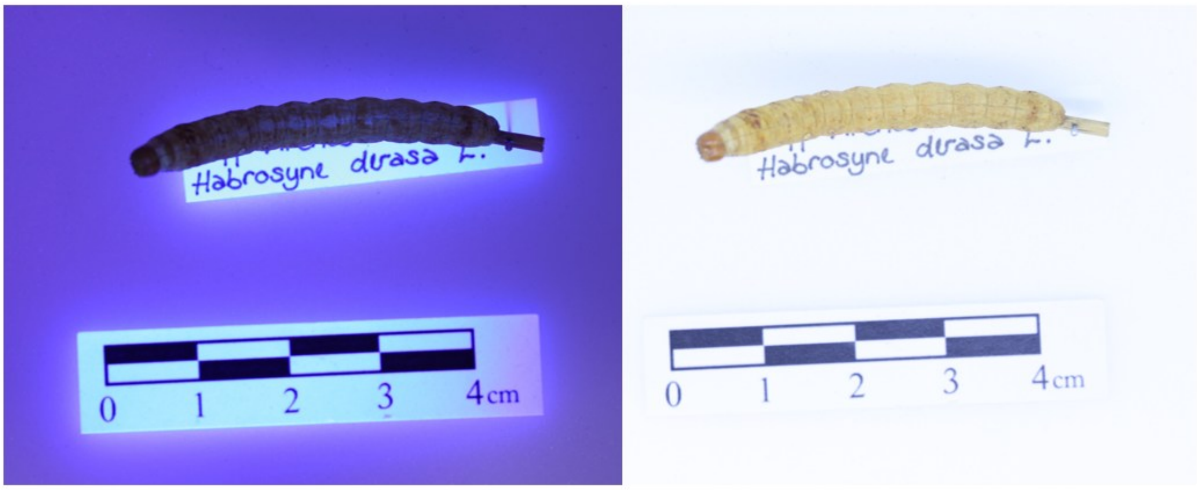


Buff Arches *Habrosyne pyritoides*

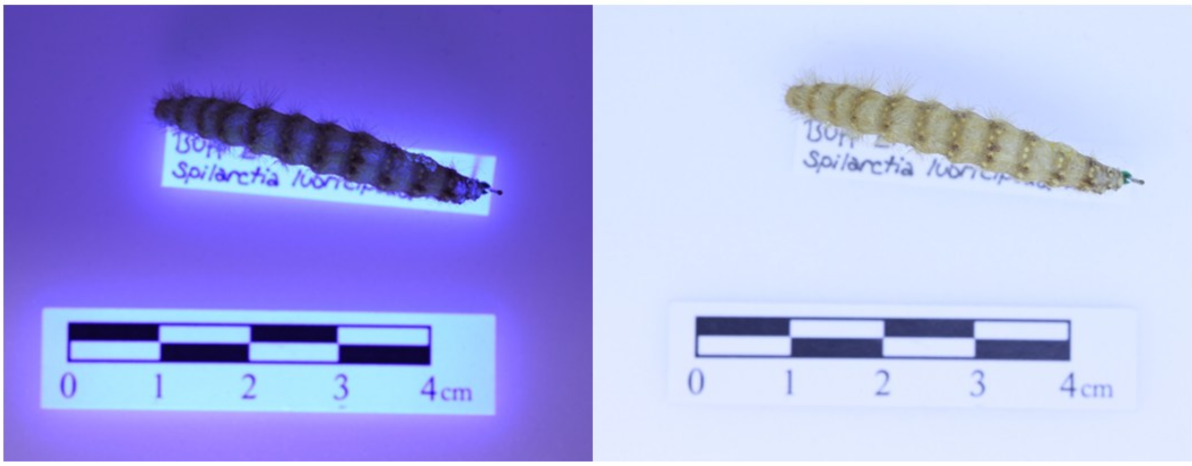


Buff Ermine *Spilosoma luteum*

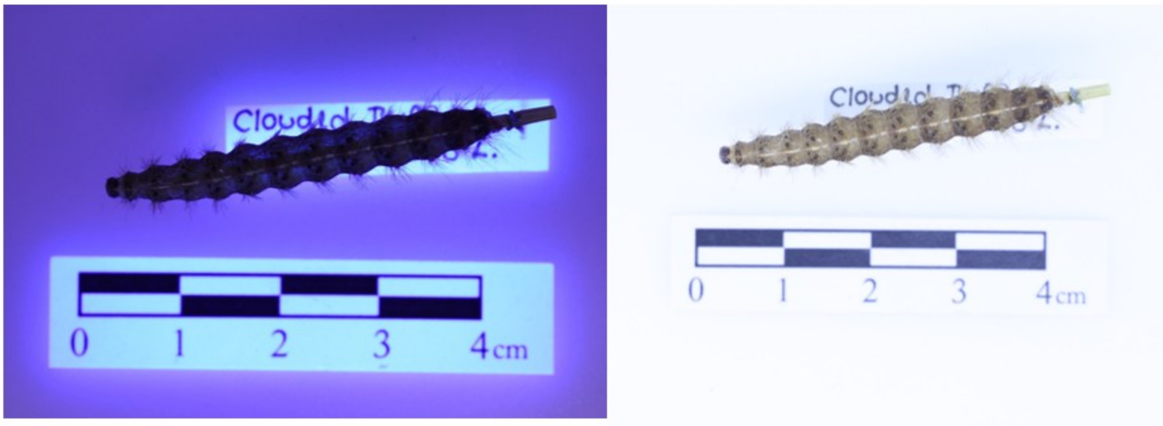


Clouded Buff *Diacrisia sannio*

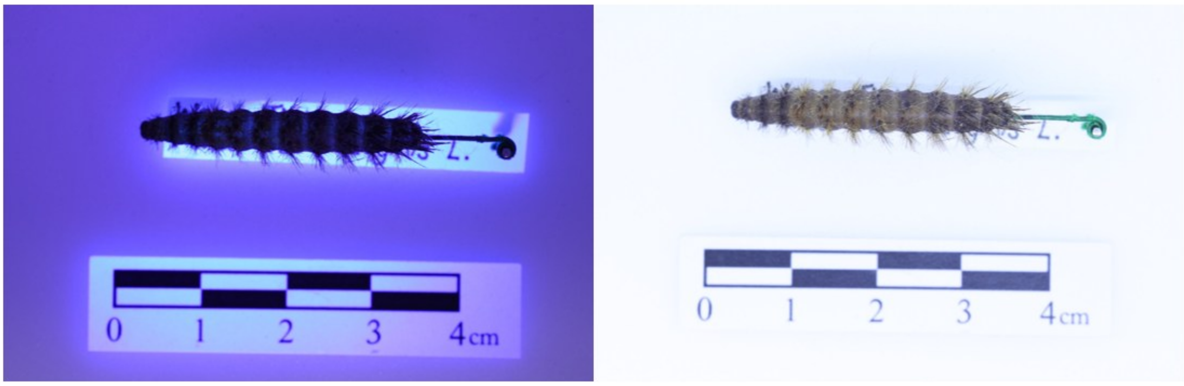


Wood Tiger *Arctia plantaginis*

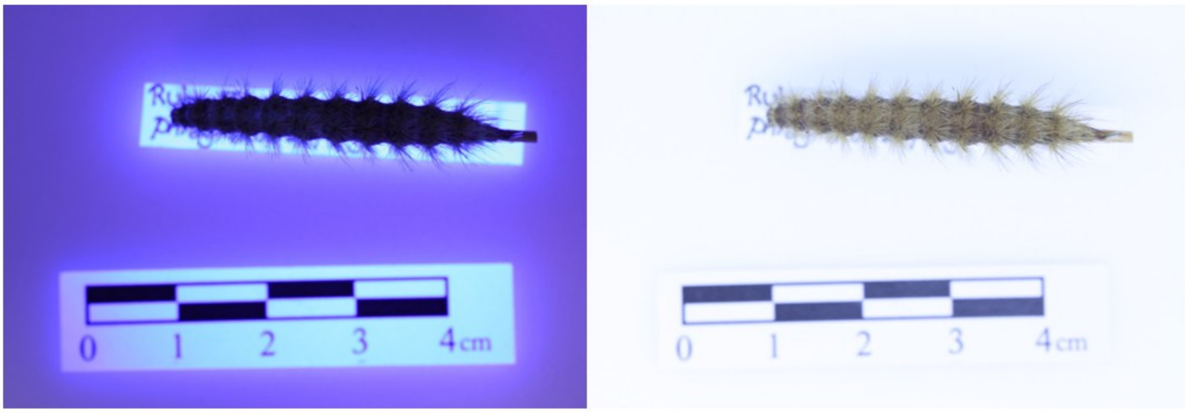


Ruby Tiger *Phragmatobia fuliginosa*

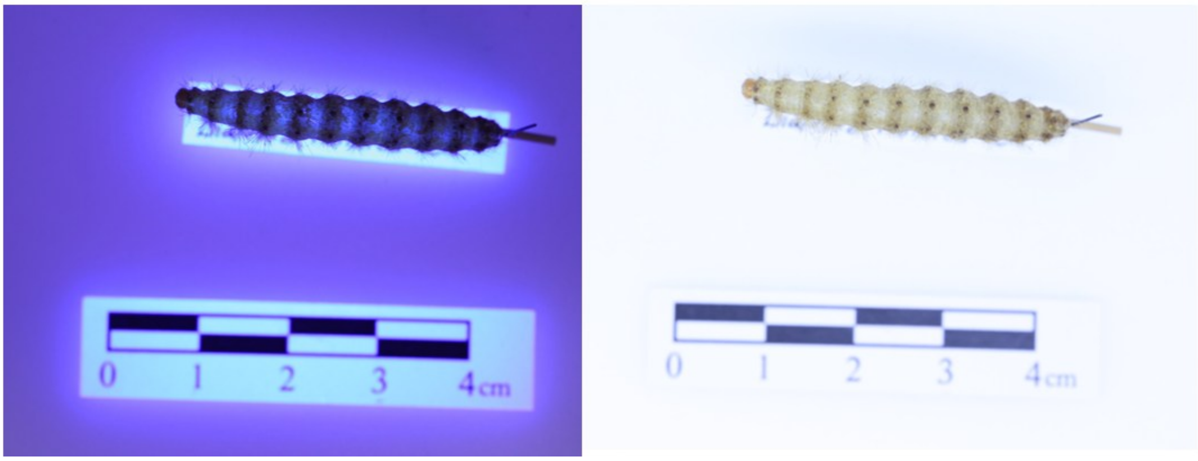


The Muslin *Diaphora mendica*

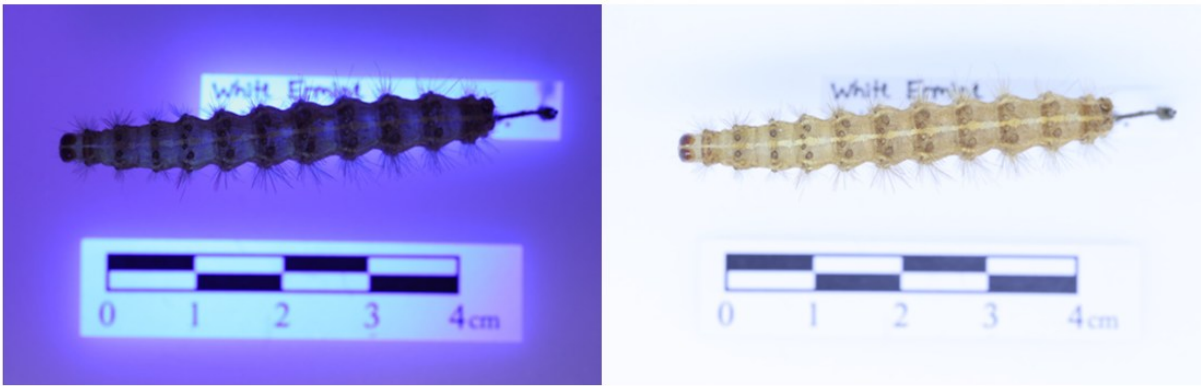


White Ermine *Spilosoma lubricipeda*

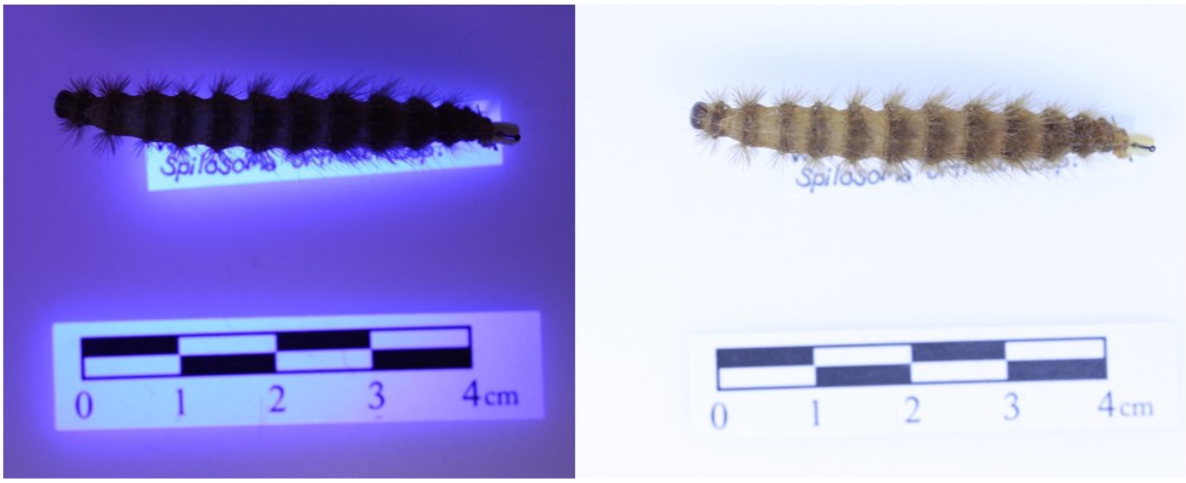


Water Ermine *Spilosoma urticae*

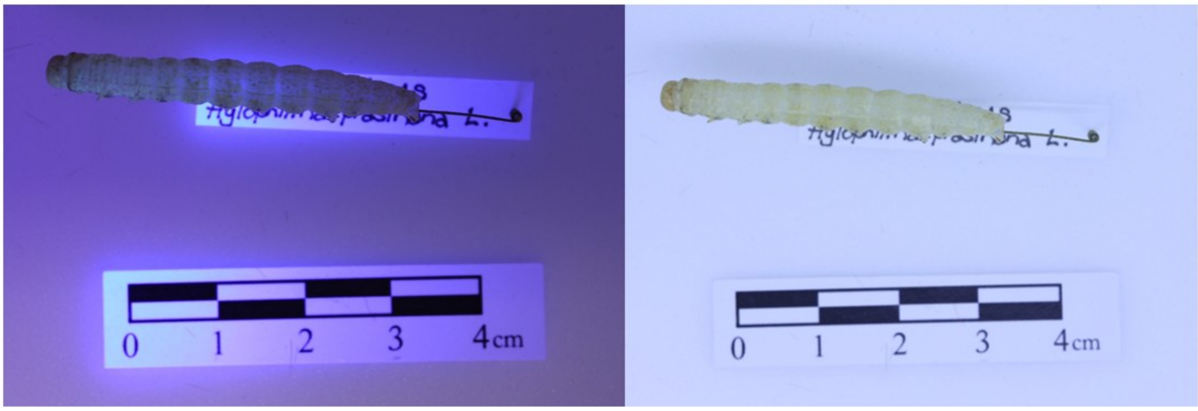


Green Silver Lines *Pseudoips prasinana*

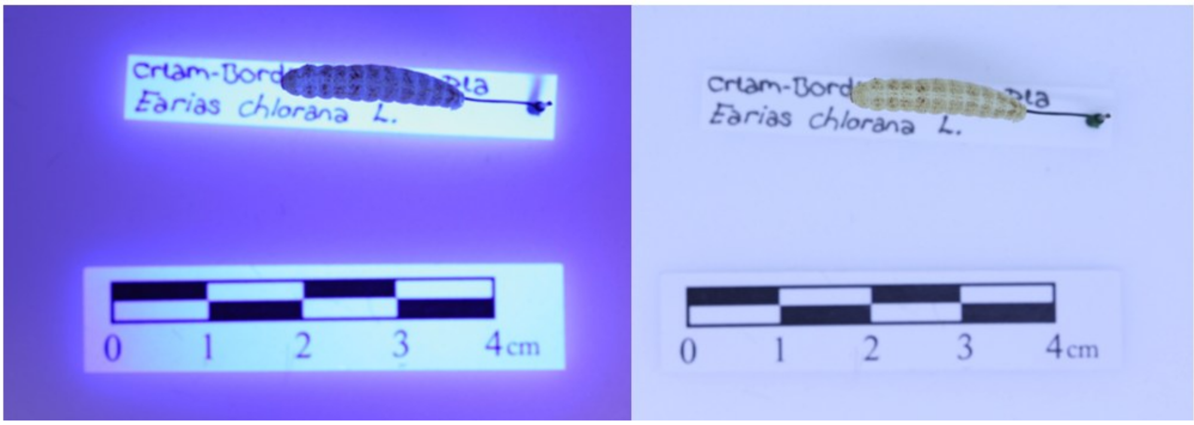


Cream-bordered Green Pea *Earias clorana*

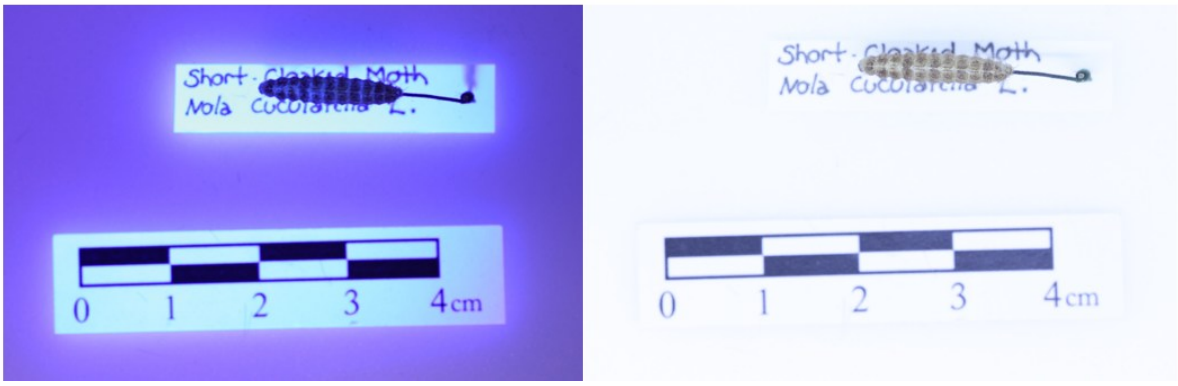


Short-cloaked moth *Nola cucullatella*

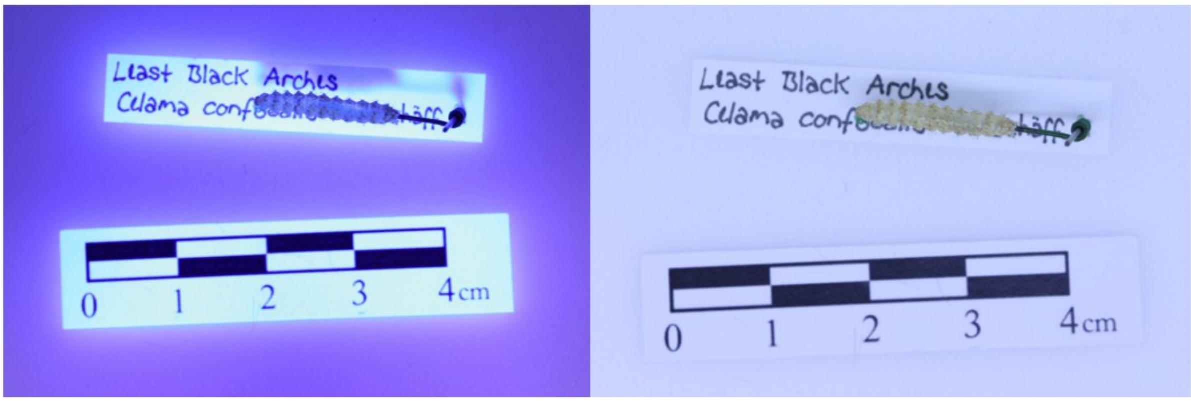


Least Black Arches *Nola confusalis*

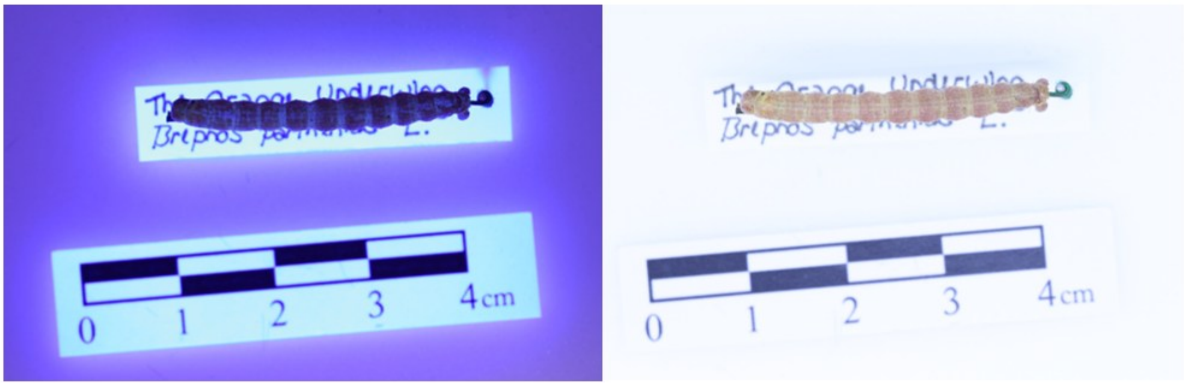


The Orange Underwing *Archiearis parthenias*

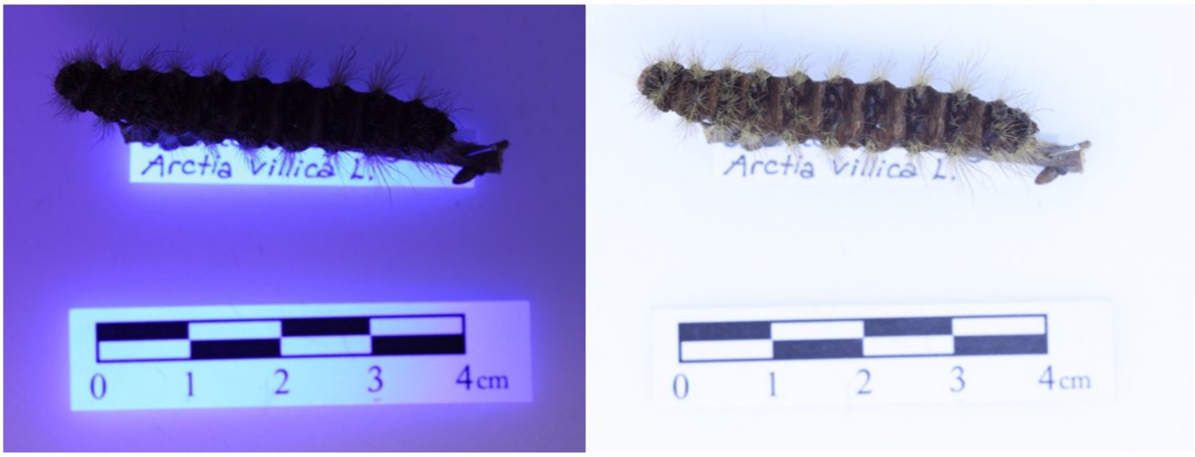


Cream-spot Tiger *Arctia villica*

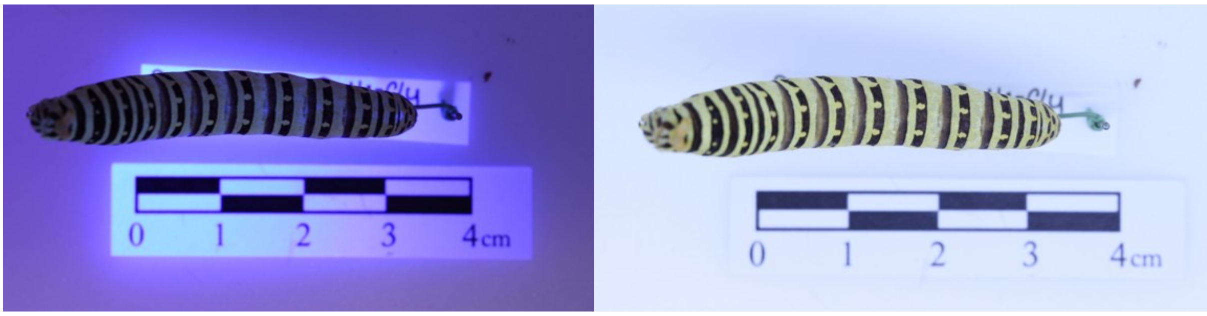


Swallowtail butterfly *Papilio machaon*

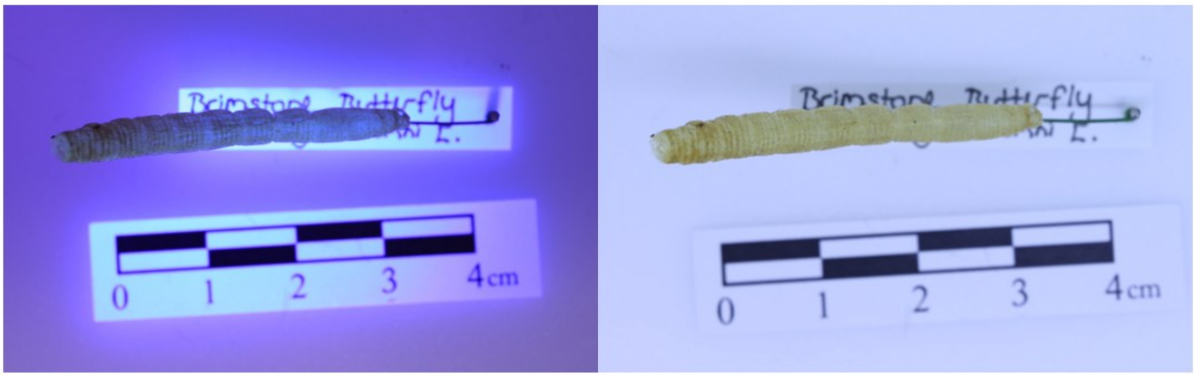


Brimstone butterfly *Gonepteryx rhamni*

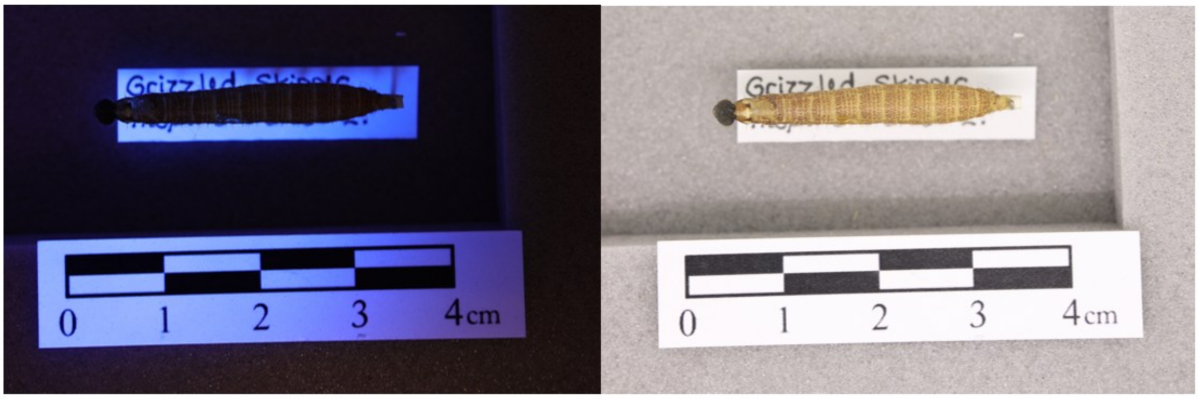


Grizzled Skipper *Pyrgus malvae*

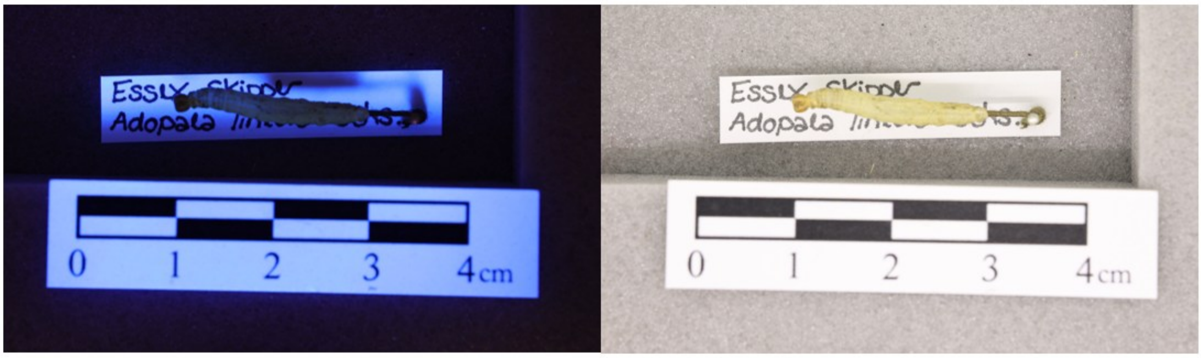


Essex Skipper *Thymelicus lineola*

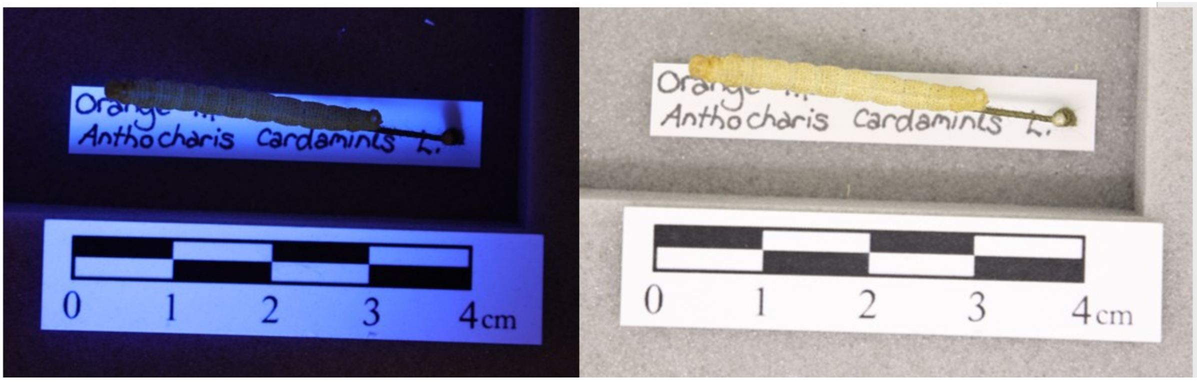


Orange-tip *Anthocharis cardamines*

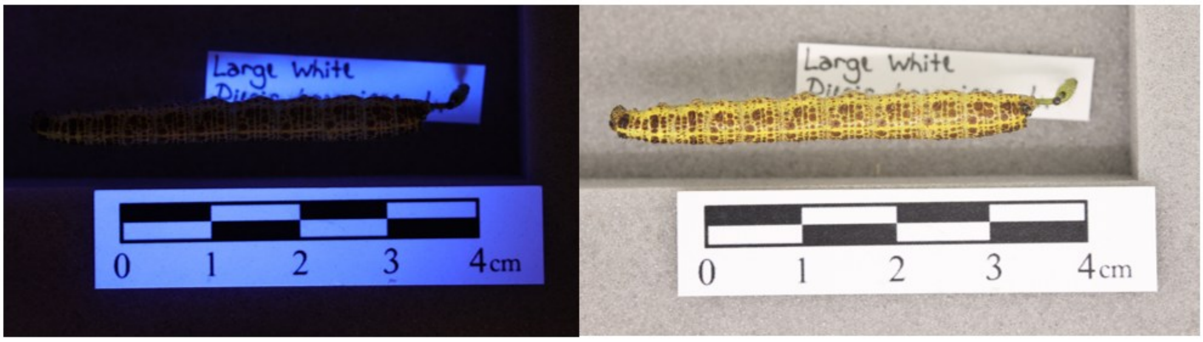


Large White *Pieris brassicae*

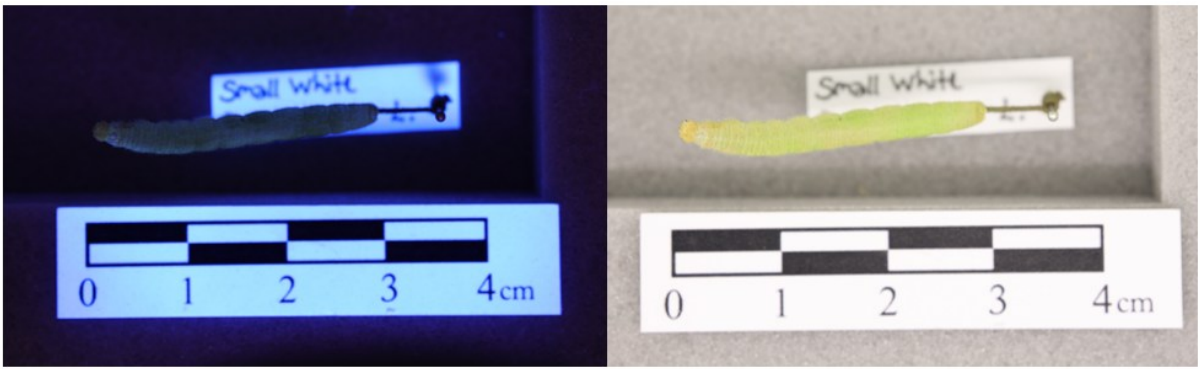


Small White *Pieris rapae*

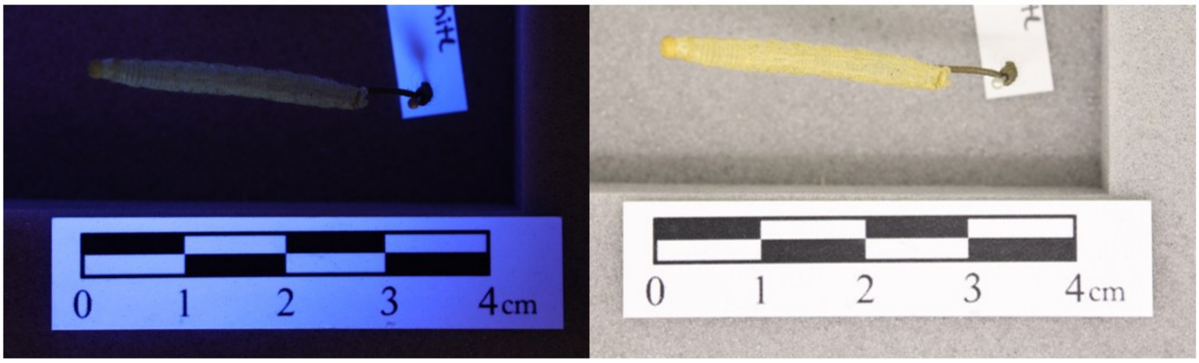


Green-veined White *Pieris napi*

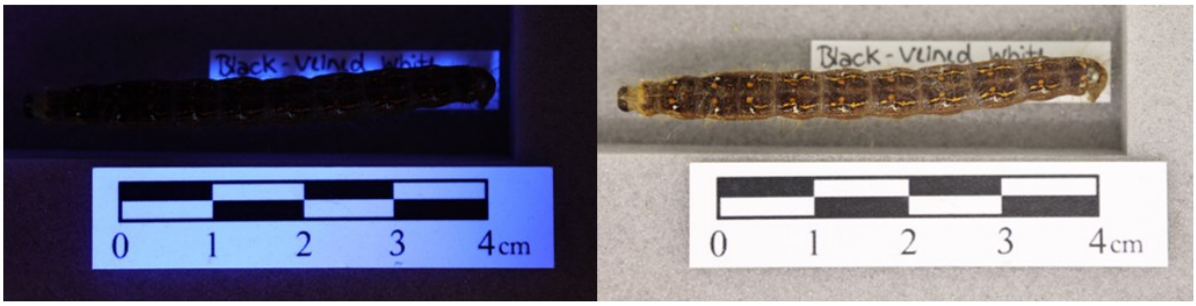


Black-veined White *Aporia crataegi*

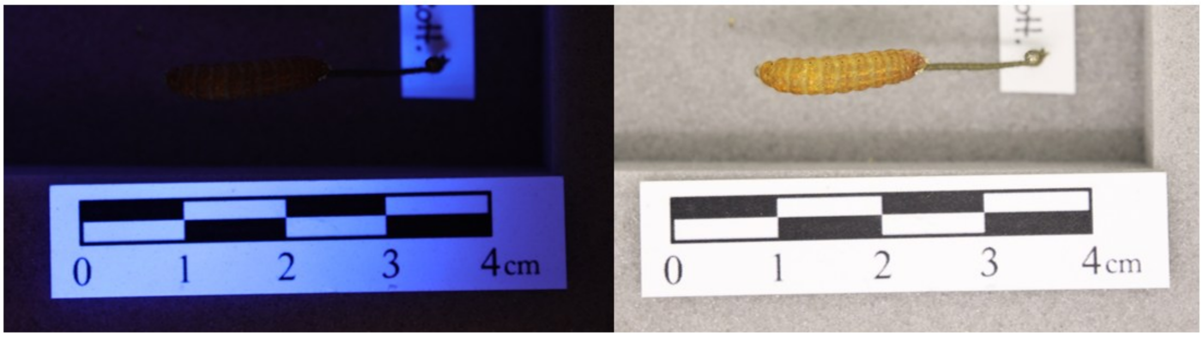


Adonis Blue *Polyommatus bellargus*

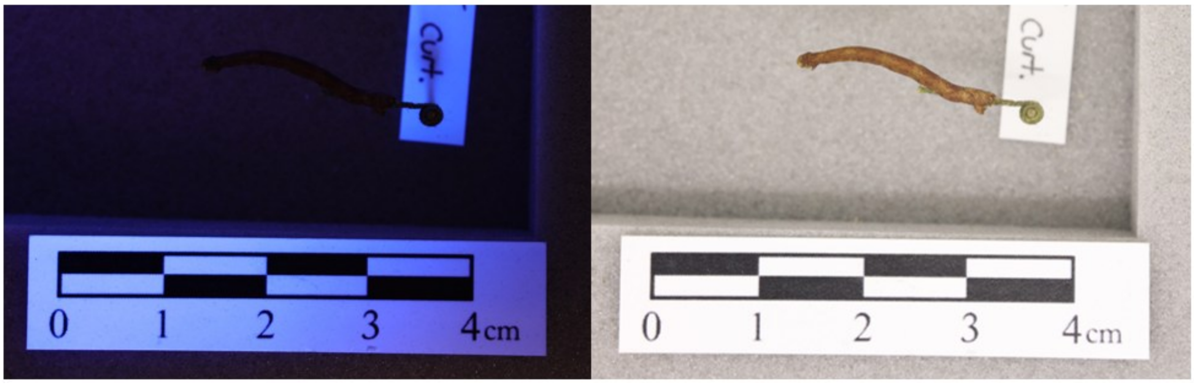


Sloe Carpet *Aleucis distinctata*

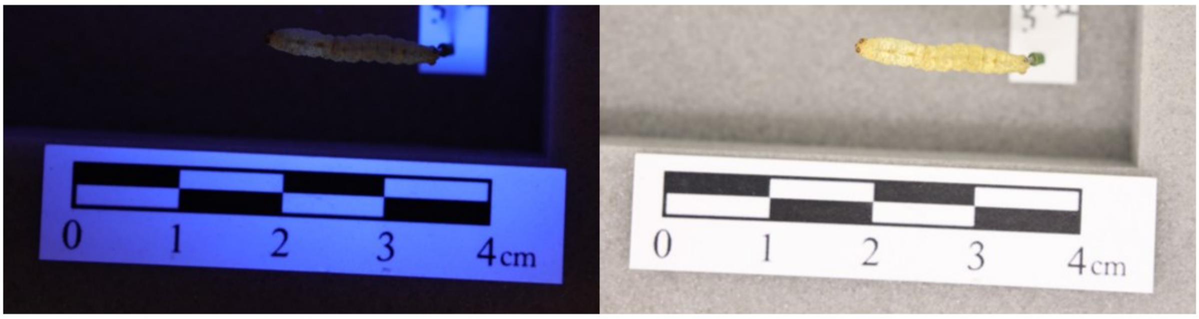


White-pinion Spotted *Lomographa bimaculata*

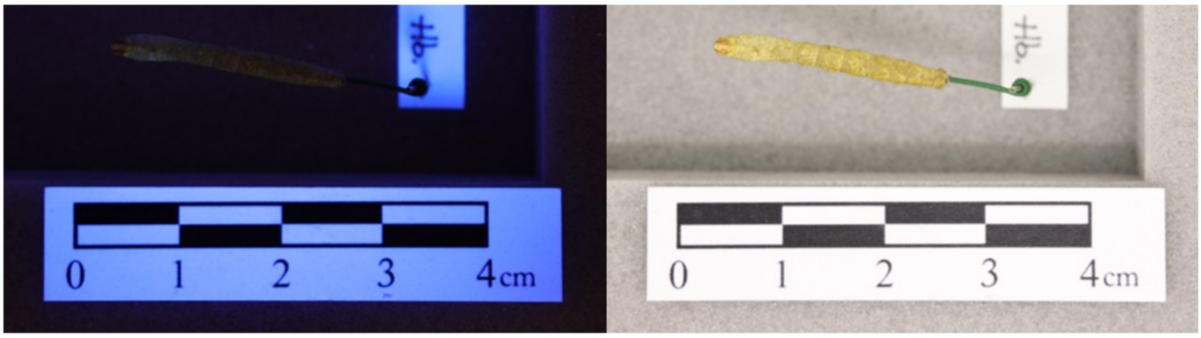


Clouded Silver *Lomographa temerata*

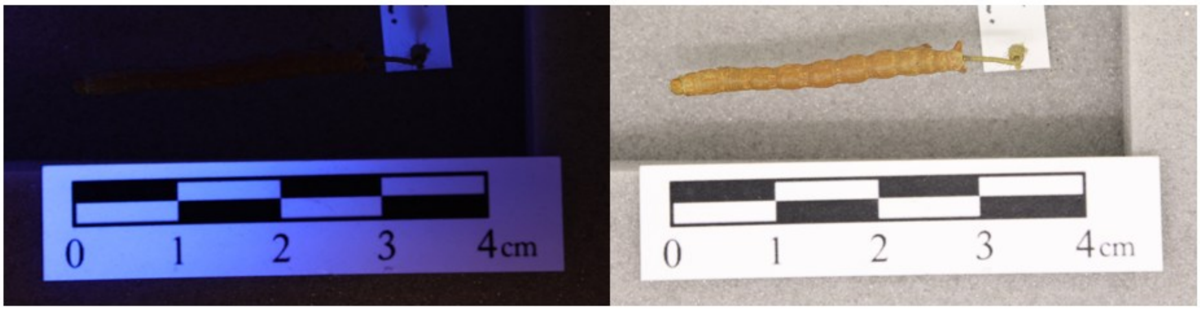


Common White Wave *Cabera pusaria*

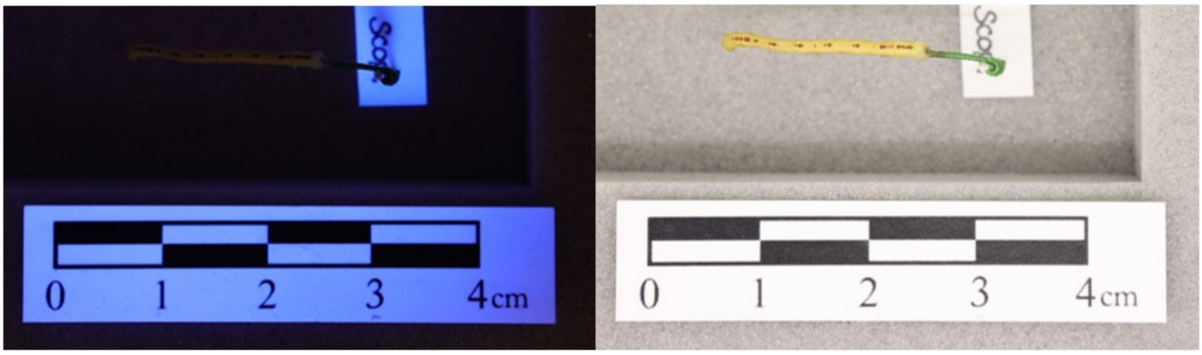


Common Wave *Cabera exanthemata*

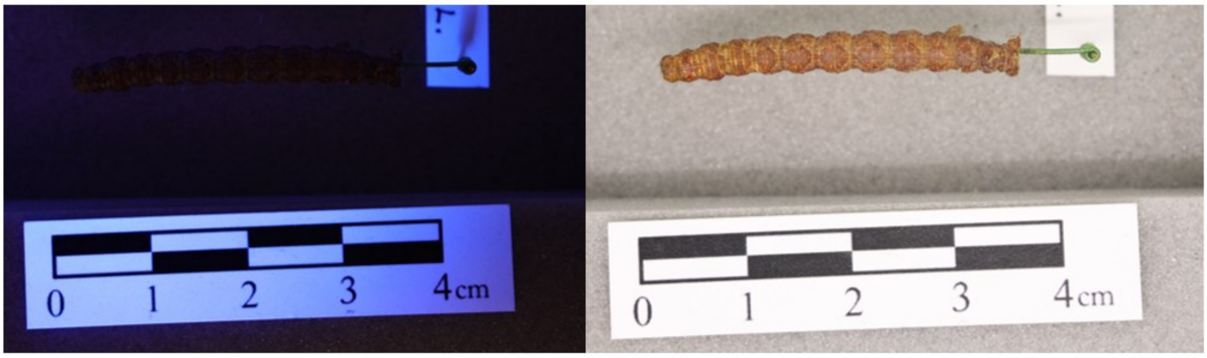


Barred Red *Hylaea fasciaria*

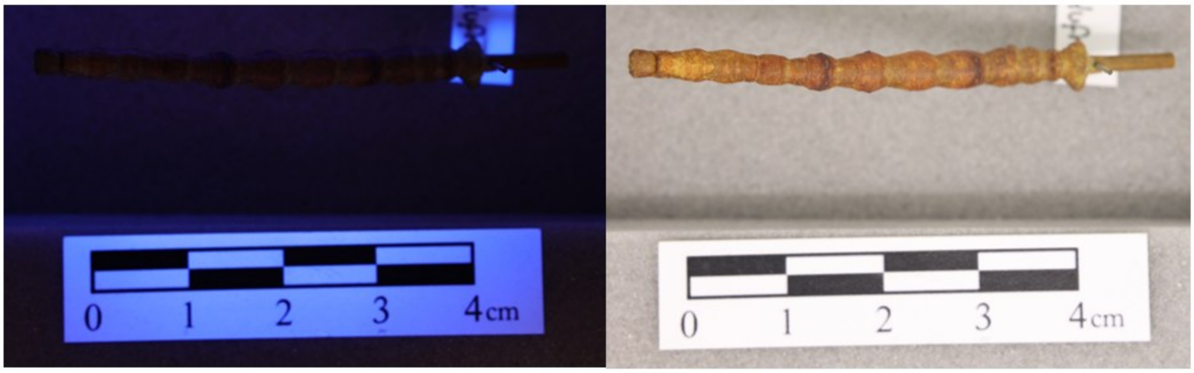


August Thorn *Ennomos quercinaria*

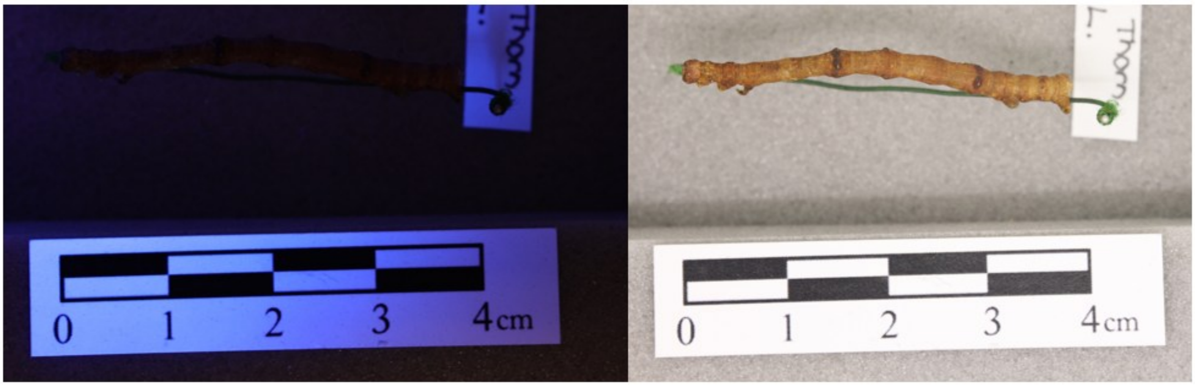


Canary-shouldered Thorn *Ennomos alniaria*

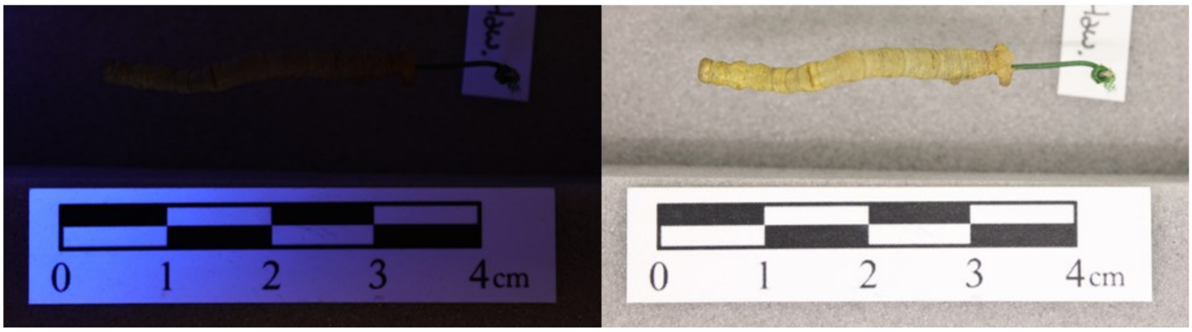


Dusky Thorn *Ennomos fuscantaria*

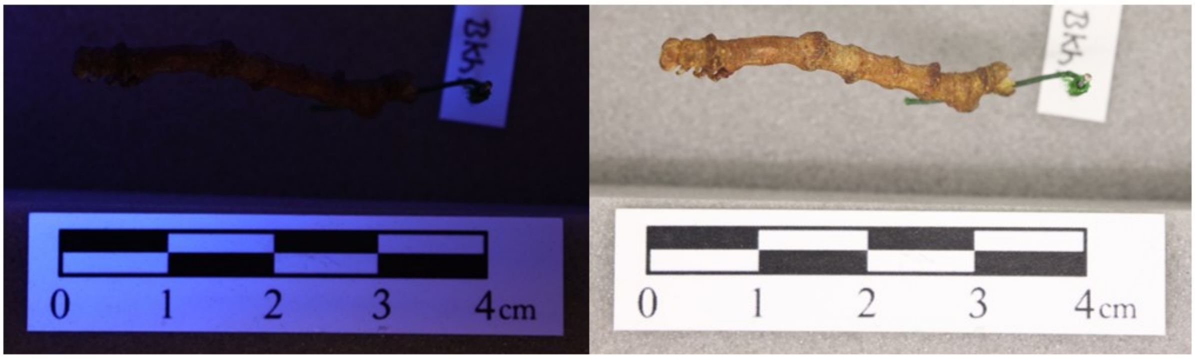


September Thorn *Ennomos erosaria*

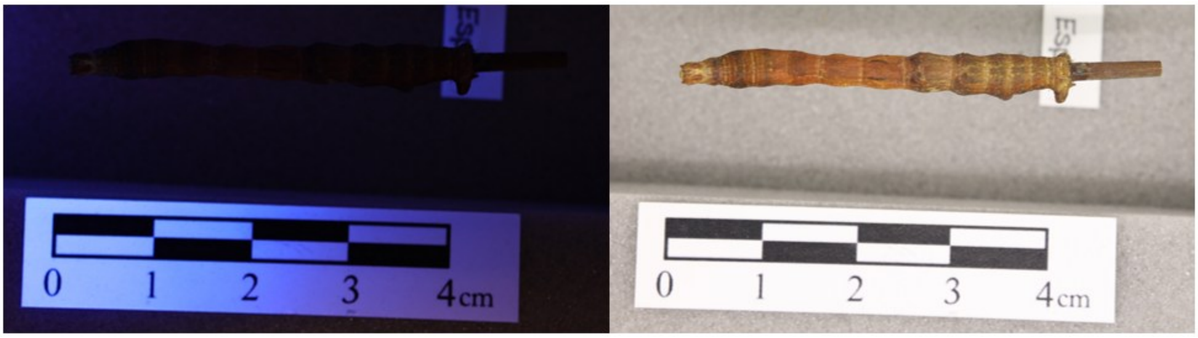


Early Thorn *Selenia dentaria*

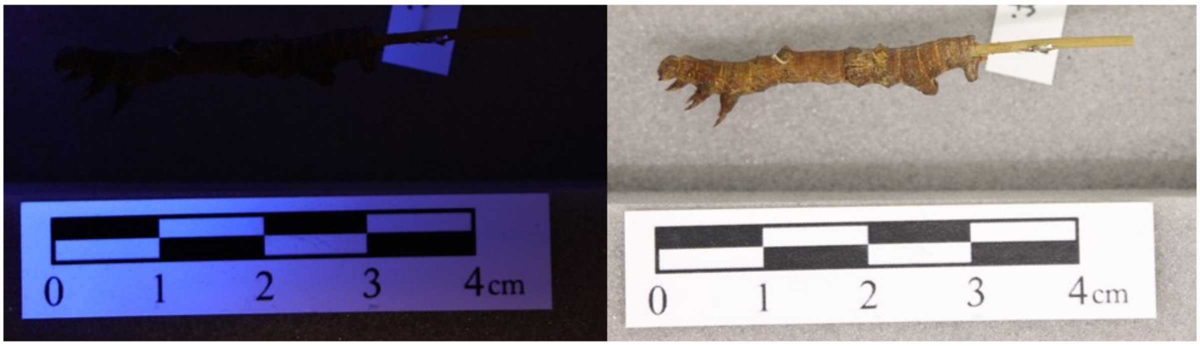


Lunar Thorn *Selebia lunularia*

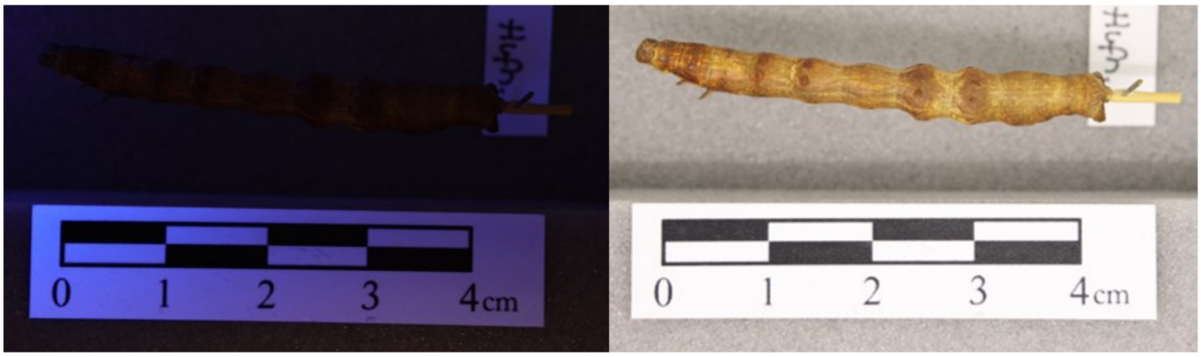


Purple Thorn *Selenia tetralunaria*

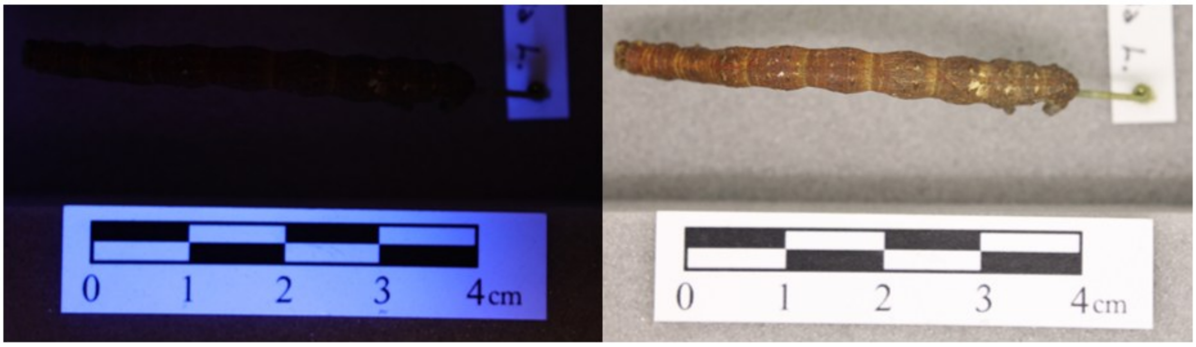


Lilac Beauty *Apeira syringaria*

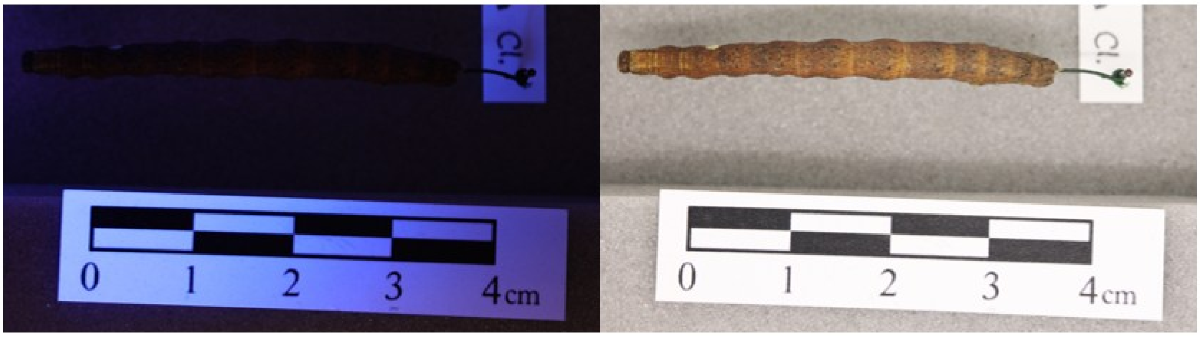


Scalloped Hazel *Odontopera bidentata*

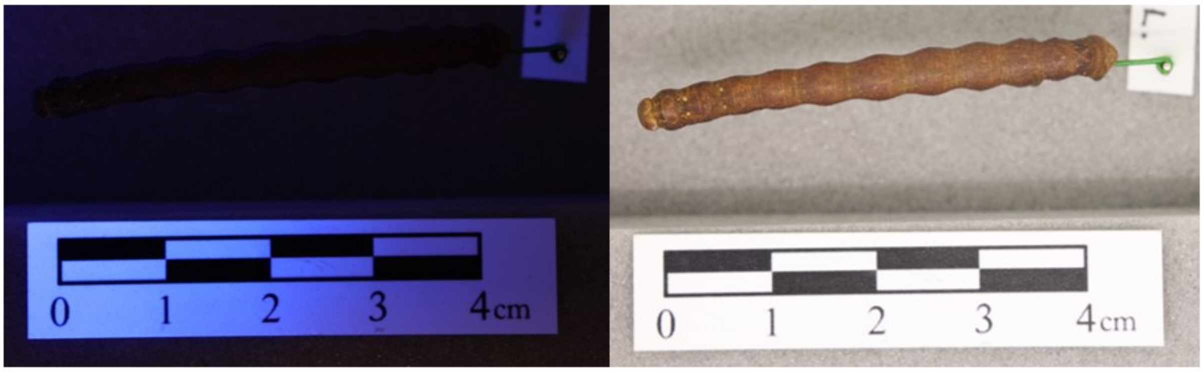


Feathered Thorn *Colotois pennaria*

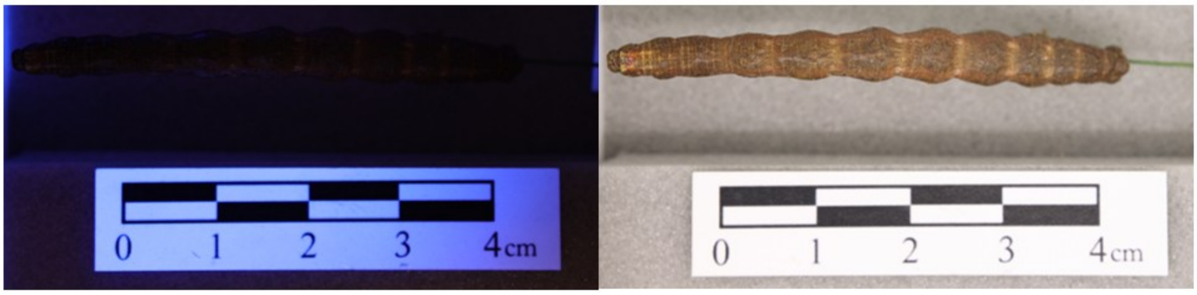


Scalloped Oak *Crocallis elinguaria*

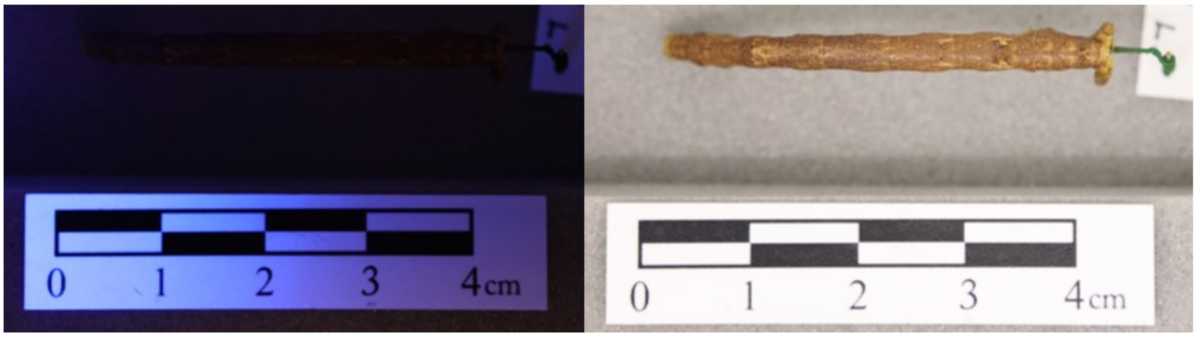


The Orange moth *Angerona prunaria*

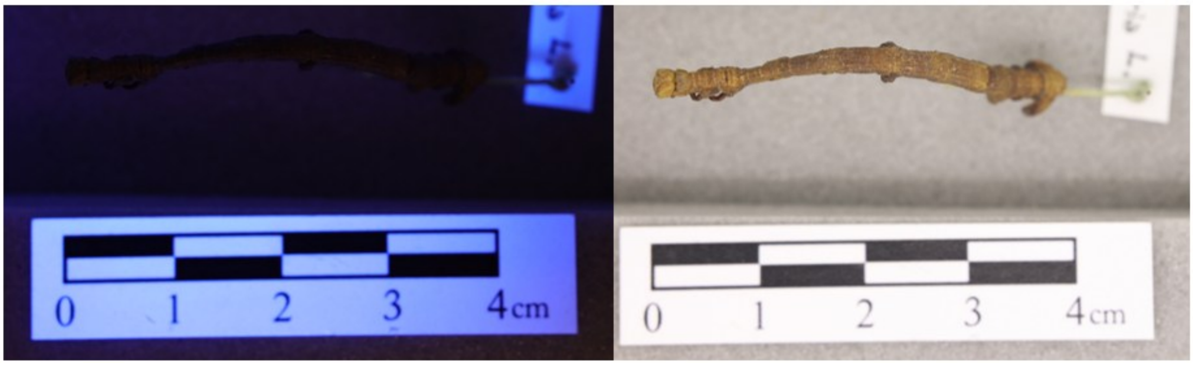


Swallow-tailed moth *Ourapteryx sambucaria*

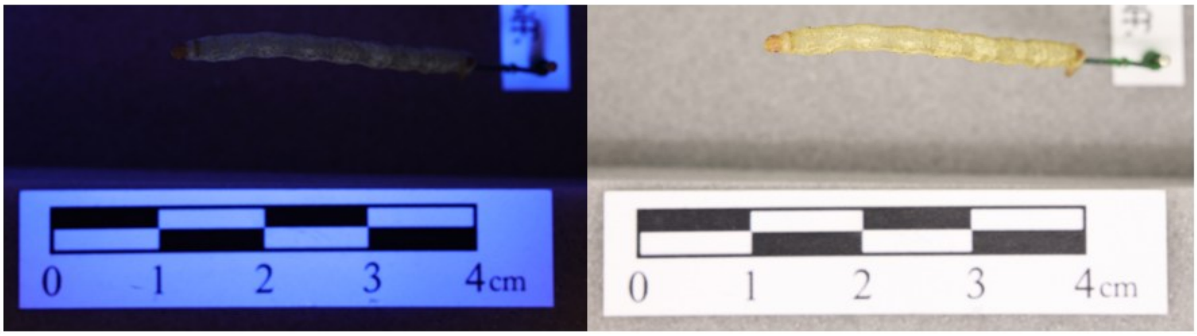


Shoulder Stripe *Earophila badiata*

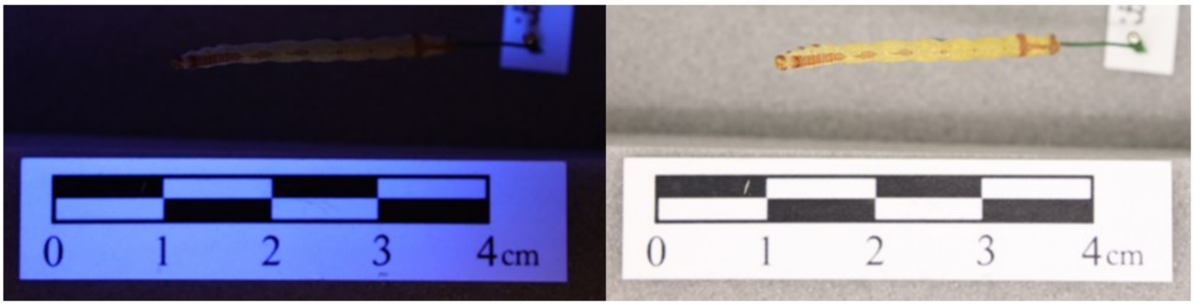


The Streamer *Anticlea derivata*

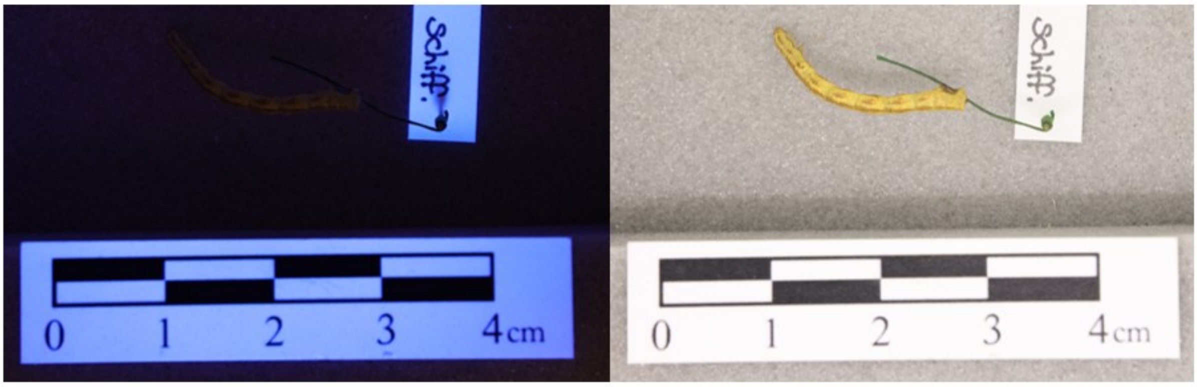


Lime-specked Pug *Eupithecia centaureata*

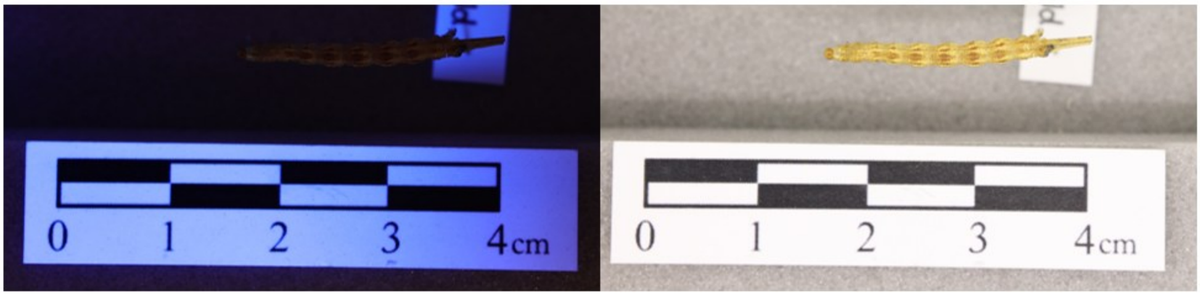


The Bleached Pug *Eupithecia expallidata*

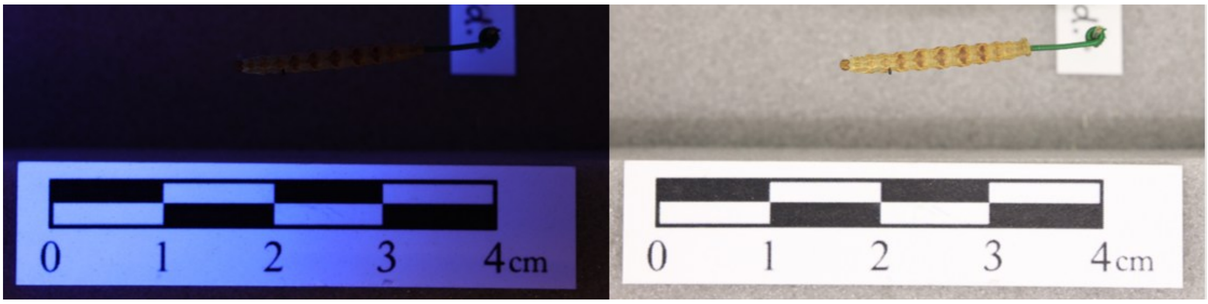


Currant Pug *Eupithecia assimilata*

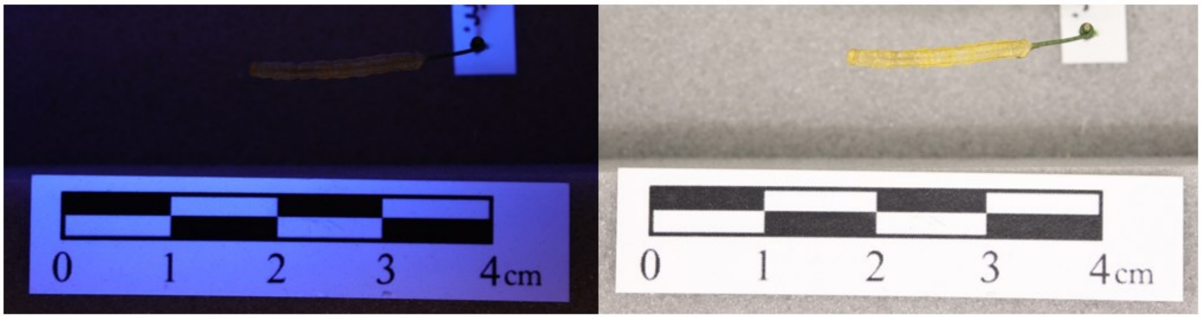


Larch Pug *Eupithecia lariciata*

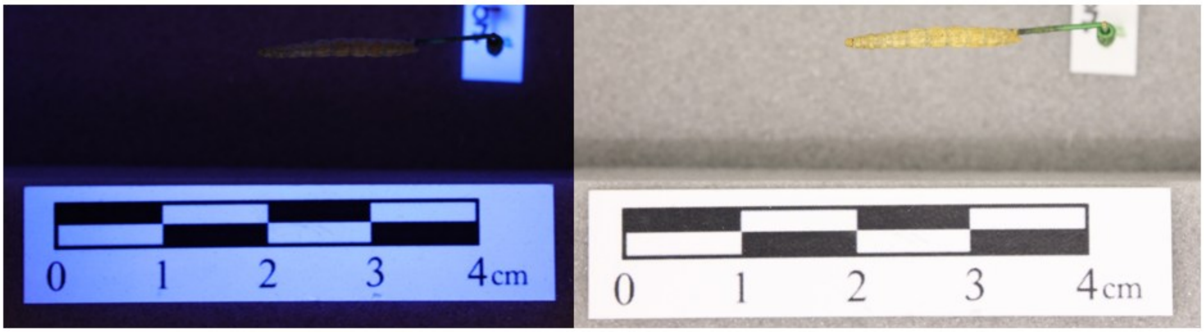


Plain Pug *Eupithecia simpliciata*

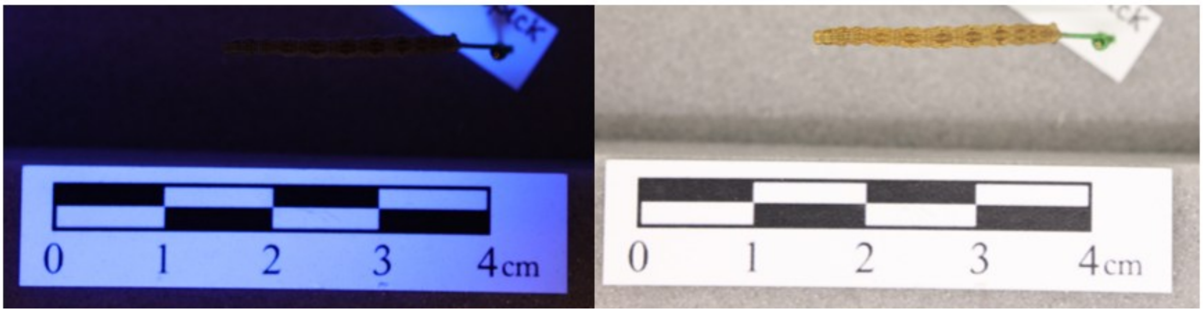


Tawny Speckled Pug *Eupithecia icterata*

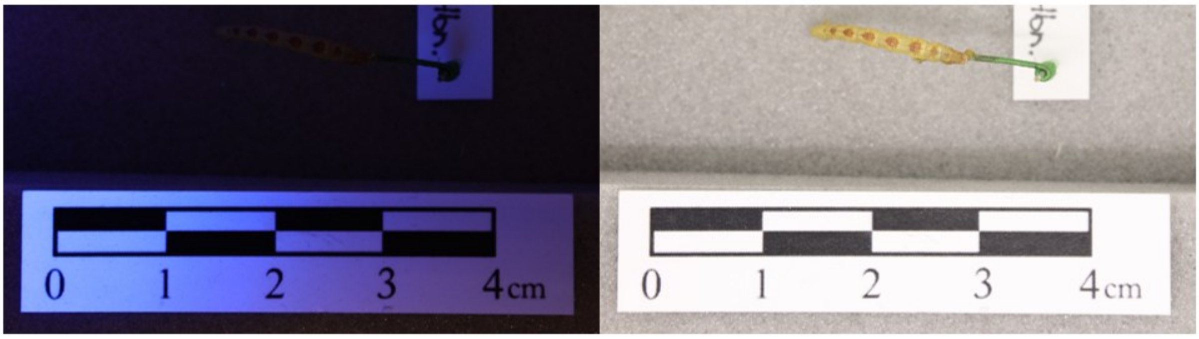


Mottled Pug *Eupithecia exiguata*

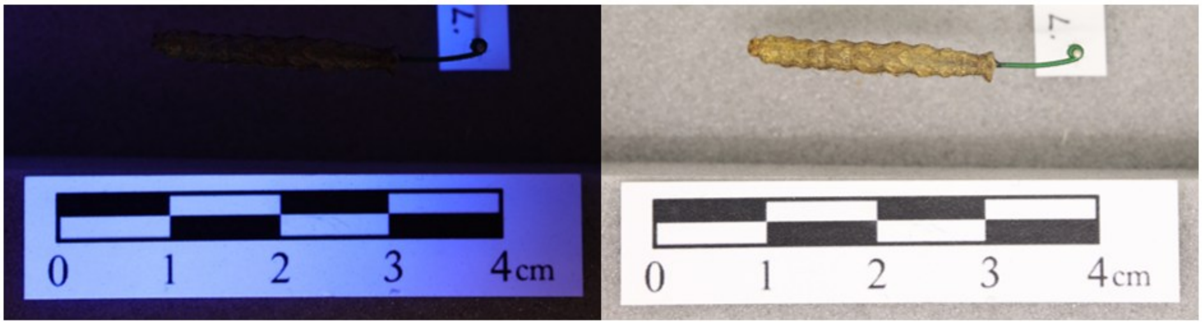


Dark Spinach *Pelurga comitata*

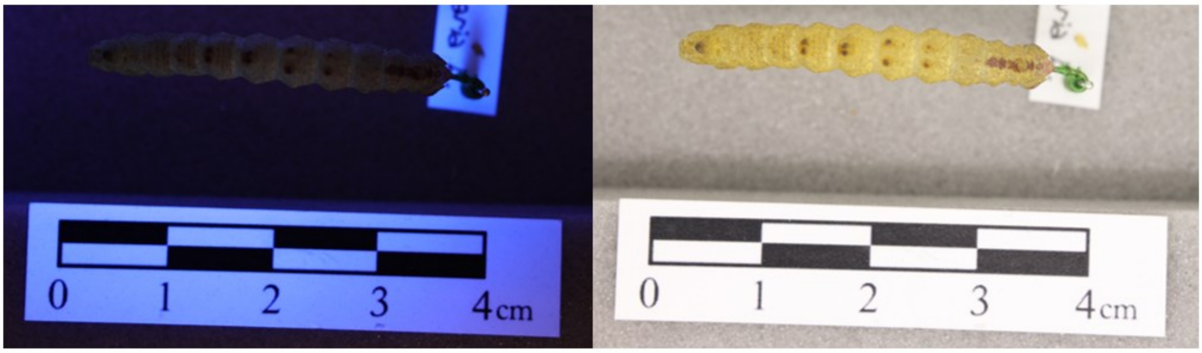


Large Emerald *Geometra papilionaria*

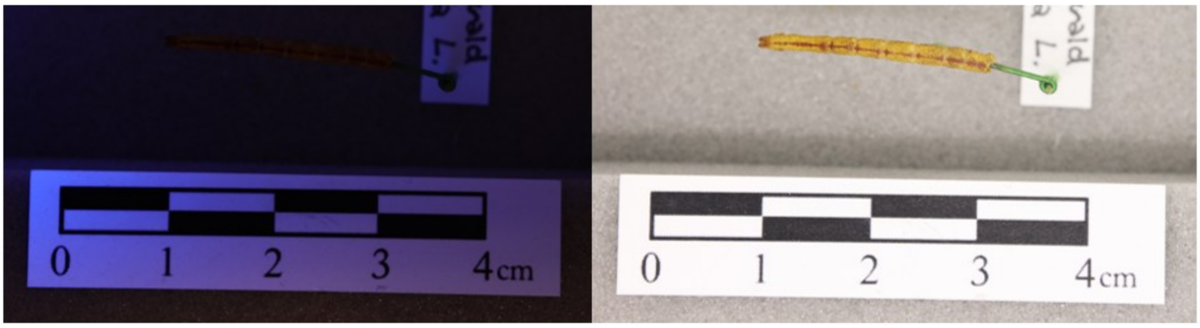


Small Grass Emerald *Chlorissa viridata*

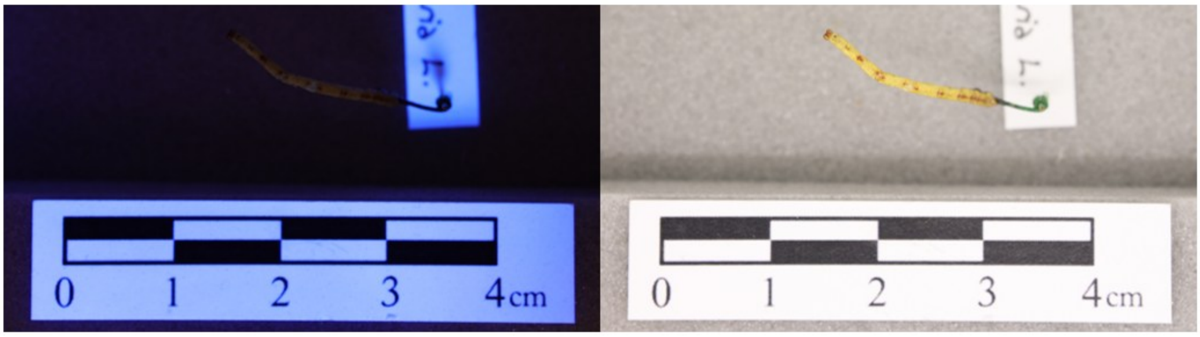


Little Emerald *Jodis lacteraria*

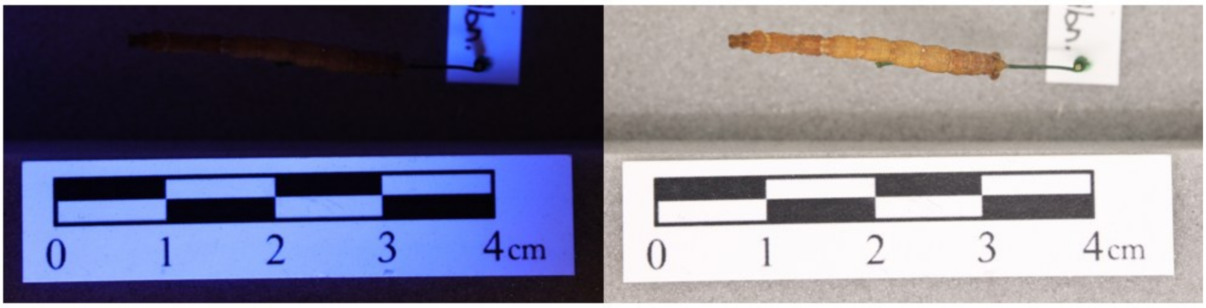


Common Emerald *Hemithea aestivaria*

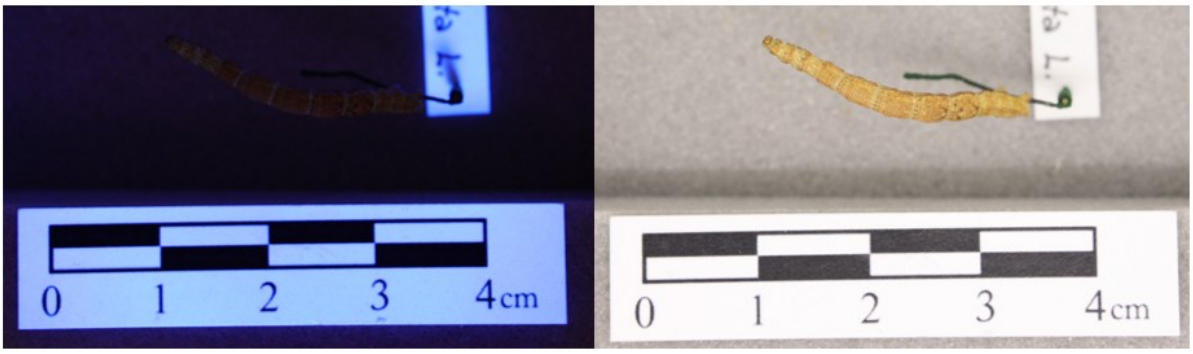


The Riband Wave *Idaea aversata*

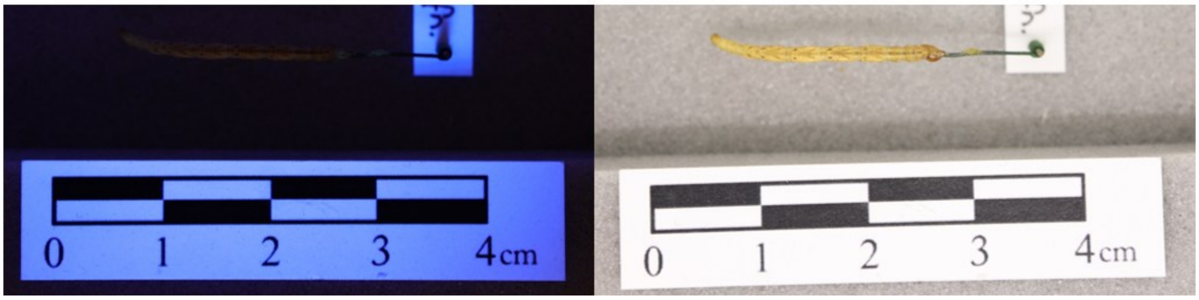


Single-dotted Wave *Idaea dimidiate*

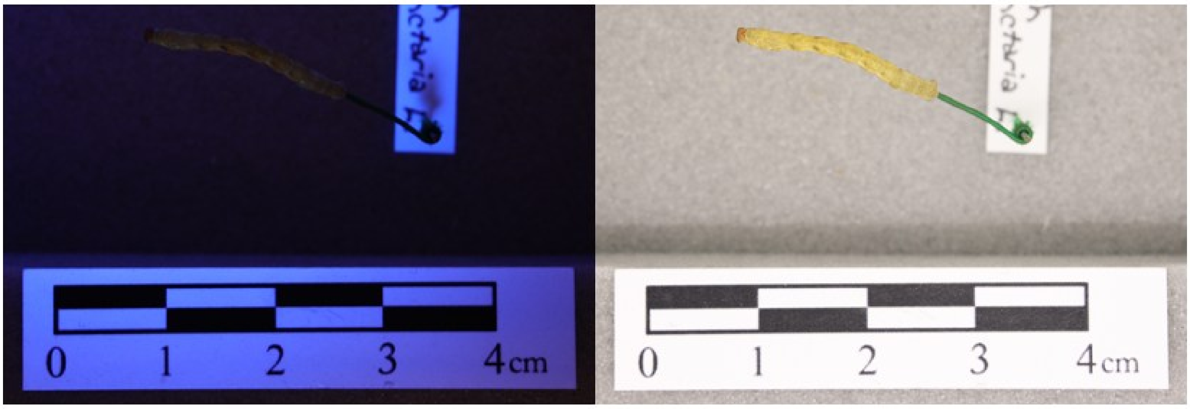


Maiden’s Blush *Cyclophora punctaria*

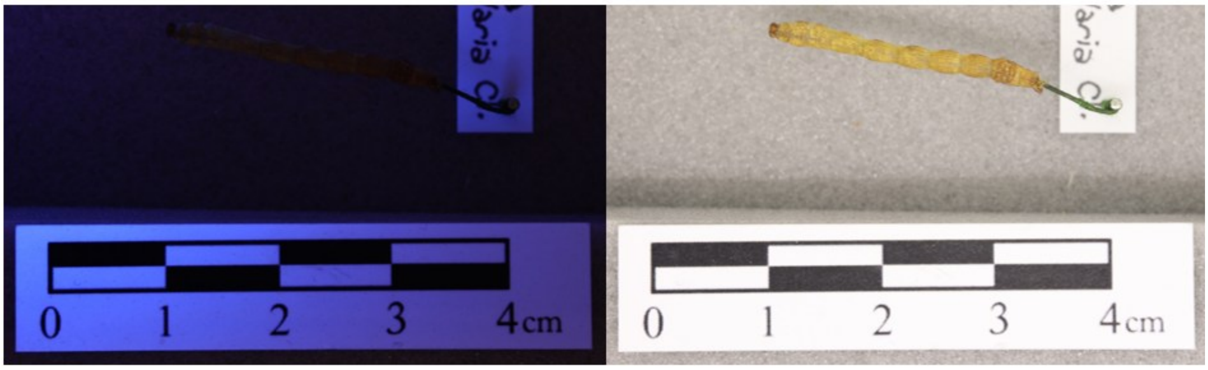


The Birch Mocha *Cyclophora pendularia*
